# Cholinergic and noradrenergic modulation shape complementary features of dendritic calcium spikes in layer 5 pyramidal neurons

**DOI:** 10.64898/2026.12.01.770448

**Authors:** Gili Kupferman, Arco Bast, Bradley C Rauscher, Natalie Fomin-Thunemann, Daria Bogatova, Nathan X. Chai, Anna Devor, Marcel Oberlaender, Michael London

## Abstract

Layer 5 pyramidal neurons (L5PCs) integrate sensory and contextual inputs via apical dendritic Ca^2+^ spikes, driving somatic bursts and perceptual detection. Acetylcholine (ACh) and norepinephrine (NE) dynamically modulate L5PC dendrites by enhancing R-type (Ca_V_2.3) and suppressing HCN (Ih) channels, respectively, yet their joint impact remains unclear. Here, we combined widefield imaging of ACh or NE (GRAB-ACh3.0/GRAB-NE3.1) and Ca^2+^ (jRGECO1a) in awake mice with a validated ensemble of 37 biophysical L5PC models. Driving these models with deconvolved neuromodulator dynamics reproduced the neuromodulator-Ca^2+^ coupling observed in vivo. Under simulated whisker deflections, ACh and NE additively shifted the dendritic Ca^2+^-spike threshold, reaching peak sensitivity when co-elevated. Mechanistically, NE governed Ca^2+^-spike threshold and the coincidence-detection window, whereas ACh controlled spike duration, displacing ongoing activity along distinct axes under naturalistic synaptic drive. Thus, ACh and NE exert complementary control over dendritic Ca^2+^ spikes, enabling behavioral states to tune sensory sensitivity and cortical output.

## Introduction

Layer 5 pyramidal neurons (L5PCs) constitute a major output pathway of the neocortex, with axons projecting to cortical and subcortical targets (Harris and Shepherd, 2015). Their basal and apical dendrites extend across cortical layers, positioning them to integrate signals arriving at spatially distinct cellular compartments. Active dendritic conductances shape this integration by supporting nonlinear synaptic processing (Schiller et al., 1997; Major et al., 2013; Stuart and Spruston, 2015). In particular, backpropagating action potentials paired with apical dendritic depolarization can trigger dendritic Ca²⁺ spikes and somatic bursts (Larkum et al., 1999a, 1999b). Such interactions between somatic and apical compartments have been proposed to associate feedforward sensory signals with feedback or contextual information and to regulate L5PC gain and firing mode (Larkum et al., 2004; Larkum, 2013). Consistent with this interpretation, corticocortical feedback can recruit nonlinear dendritic events (Fişek et al., 2023). This integration is behaviorally consequential: dendritic calcium activity in L5PCs causally contributes to perceptual detection and threshold, and gates descending cortical output (Takahashi et al., 2016, 2020; Maristany de las Casas et al., 2026).

Neuromodulatory systems dynamically regulate the integrative state of L5PCs in ways that vary with arousal, movement, attention, and task engagement. Two prominent examples are acetylcholine (ACh), released by projections from the basal forebrain, and norepinephrine (NE), released primarily by projections from the locus coeruleus (Aston-Jones and Cohen, 2005; Sara, 2009; Hangya et al., 2015). Cholinergic and noradrenergic signals are partially coordinated during wakefulness but are not interchangeable. Noradrenergic activity is particularly associated with rapid transitions in arousal, whereas cholinergic activity can remain elevated during sustained locomotion and behavioral engagement (Reimer et al., 2016). Their coordination also varies across cortical locations and behavioral conditions (Collins et al., 2023; Wang et al., 2025). Cortical neurons therefore encounter continuously changing combinations of ACh and NE rather than isolated or static levels of either modulator.

At the cellular level, ACh and NE influence dendritic excitability through multiple receptors, conductances, and circuit mechanisms. Here, we focus on two experimentally established pathways that act directly on L5PC apical dendrites. Muscarinic cholinergic signaling enhances R-type calcium-channel (CaV2.3) activity, facilitating dendritic plateau potentials and Ca²⁺ spikes without producing an equivalent increase in somatic excitability (Williams and Fletcher, 2019). Muscarinic signaling also contributes to effective coupling between distal apical dendrites and the soma in the awake cortex (Suzuki and Larkum, 2020), albeit via a different mechanism. In parallel, HCN channels electrically compartmentalize the apical tuft and limit the initiation and spread of regenerative dendritic activity (Harnett et al., 2015). Activation of α2A-adrenoceptors suppresses the dendritic hyperpolarization-activated current (Ih), thereby increasing tuft excitability and lowering the threshold for dendritic Ca²⁺ events (Labarrera et al., 2018). These pathways converge on the same nonlinear dendritic events through different biophysical mechanisms. Their combined effects therefore cannot be assumed from their effects in isolation: they could act redundantly on a common measure of excitability, regulate complementary properties of dendritic spikes, or interact synergistically. More generally, experimental studies of co-modulation show that the joint effects of neuromodulators may be additive or nonlinear, depending on their cellular targets (Li et al., 2018). How these neuromodulators dynamically shape sensory-evoked dendritic and somatic responses, and hence perception, remains unclear. In particular, it is unknown whether ACh- and NE-mediated states shift the perceptual threshold, and whether their joint effects in vivo are additive, independent, or interactive.

Here, we address this question using a combined experimental and computational approach. We first measured reporter-derived cortical ACh or NE dynamics together with calcium activity in awake mice using dual-color imaging and genetically encoded GRAB sensors (Jing et al., 2020; Feng et al., 2024). We then used these empirical dynamics to drive a heterogeneous ensemble of biophysically detailed L5PC models. We validated the models against established experimental benchmarks for somato-dendritic coincidence detection, cholinergic modulation of R-type calcium channels, and Ih-dependent regulation of apical excitability (Larkum et al., 1999a; Harnett et al., 2015; Williams and Fletcher, 2019). By examining a population of models rather than a single parameterization, we sought to distinguish robust mechanisms from effects specific to one model configuration (Prinz et al., 2004; Marder and Taylor, 2011; Hay et al., 2011; Bast et al., 2025). We systematically varied cholinergic and noradrenergic modulation to determine whether they regulate a common axis of dendritic excitability or distinct properties of Ca²⁺ spikes, including their activation threshold, duration, and somato-dendritic coincidence window. Additionally, we asked whether these relationships generalize across biophysically diverse neurons and anatomically structured, sensory-like synaptic input.

## Results

### Validation of a heterogeneous L5PC ensemble

To investigate how ACh and NE jointly shape dendritic excitability in L5PCs, we adopted an ensemble-based modeling strategy. Biophysically detailed models are degenerate, meaning many distinct combinations of ion channel parameters may reproduce the same electrophysiological phenotype (Prinz et al., 2004; Druckmann et al., 2007; Marder and Taylor, 2011; Bast and Oberlaender, 2021). Results from a single best-fit model may therefore hold only for its specific parameter set and may not generalize to other plausible models. This matters especially for neuromodulation, because models that agree under control conditions may diverge once a specific conductance is modified. To address this, we started from a previously established database of 68 biophysically detailed L5PC models (Bast and Oberlaender, 2021; Bast et al., 2025), which are based on three in vivo-recorded and reconstructed morphologies (40, 15 and 13 models, respectively). These models had been selected from large sets of models that reproduce somatic, dendritic and axonal electrophysiology observed in vitro, so as to span the range of each ion-channel parameter and different biophysical mechanisms of calcium action-potential generation. Findings conserved across this population can therefore be interpreted as mechanistically robust rather than model-specific.

Because the original models did not include R-type (CaV2.3) calcium channels, the principal molecular target of cholinergic modulation of dendritic excitability in layer 5 pyramidal neurons (Williams and Fletcher, 2019), we extended each model to incorporate this conductance. The R-type mechanism was implemented as a modified version of the generic high-voltage-activated (HVA) calcium channel present in the original models (Reuveni et al., 1993; Hay et al., 2011; Shai et al., 2015), with activation kinetics left unchanged and inactivation kinetics accelerated 4.25-fold to match the faster inactivation reported for R-type channels in layer 5 pyramidal neurons (Almog and Korngreen, 2009). This R-type conductance was substituted for a fixed proportion (50%) of the generic HVA conductance in each compartment. We selected this proportion because it preserved somatic and dendritic excitability relative to the unmodified models (Fig. S1A).

We next applied a three-stage validation procedure to ensure that each model reproduced key physiological behaviors. First, we confirmed dendritic integration using the canonical protocol of Larkum et al. (1999a): pairing a backpropagating action potential (bAP) with a distal excitatory postsynaptic potential (EPSP), each subthreshold in isolation, reliably triggered a dendritic Ca²⁺ spike and somatic burst (Fig. 1B). Second, we validated our R-type channel implementation against cholinergic modulation data from Williams and Fletcher (2019). Models had to show that increasing R-type conductance enhances dendritic excitability, specifically converting an accommodating dendritic response into sustained firing (Fig. 1D). Third, we evaluated our Ih implementation based on findings by Harnett et al. (2015). Here, a hyperpolarizing shift in the Ih activation curve had to reduce the input threshold required to evoke NMDA-spike-mediated regenerative activity in the apical tuft (Fig. 1E). We formalized these three physiological behaviors as quantitative criteria (see Methods; Fig. S1; Table S1). Because models differ in excitability, stimulus amplitudes were calibrated for each model (Methods). In total, 37 of the 68 models passed the validation (total validation error < 15; Methods; Fig. S1B). All 37 models showed coincidence detection of bAPs and distal EPSPs (Larkum et al., 1999a), increased dendritic excitability when R-type conductance was increased to simulate ACh (Williams and Fletcher, 2019), and increased tuft excitability when Ih activation was shifted to simulate NE (Harnett et al., 2015). The passing models came from two of the three morphologies (26 of 40 and 11 of 15 models), and were used for all subsequent analyses. Across the 35 fitted biophysical parameters, the passing models covered a median of 98% of the range spanned by all 68 models (Fig. S1C).

**Figure 1:**
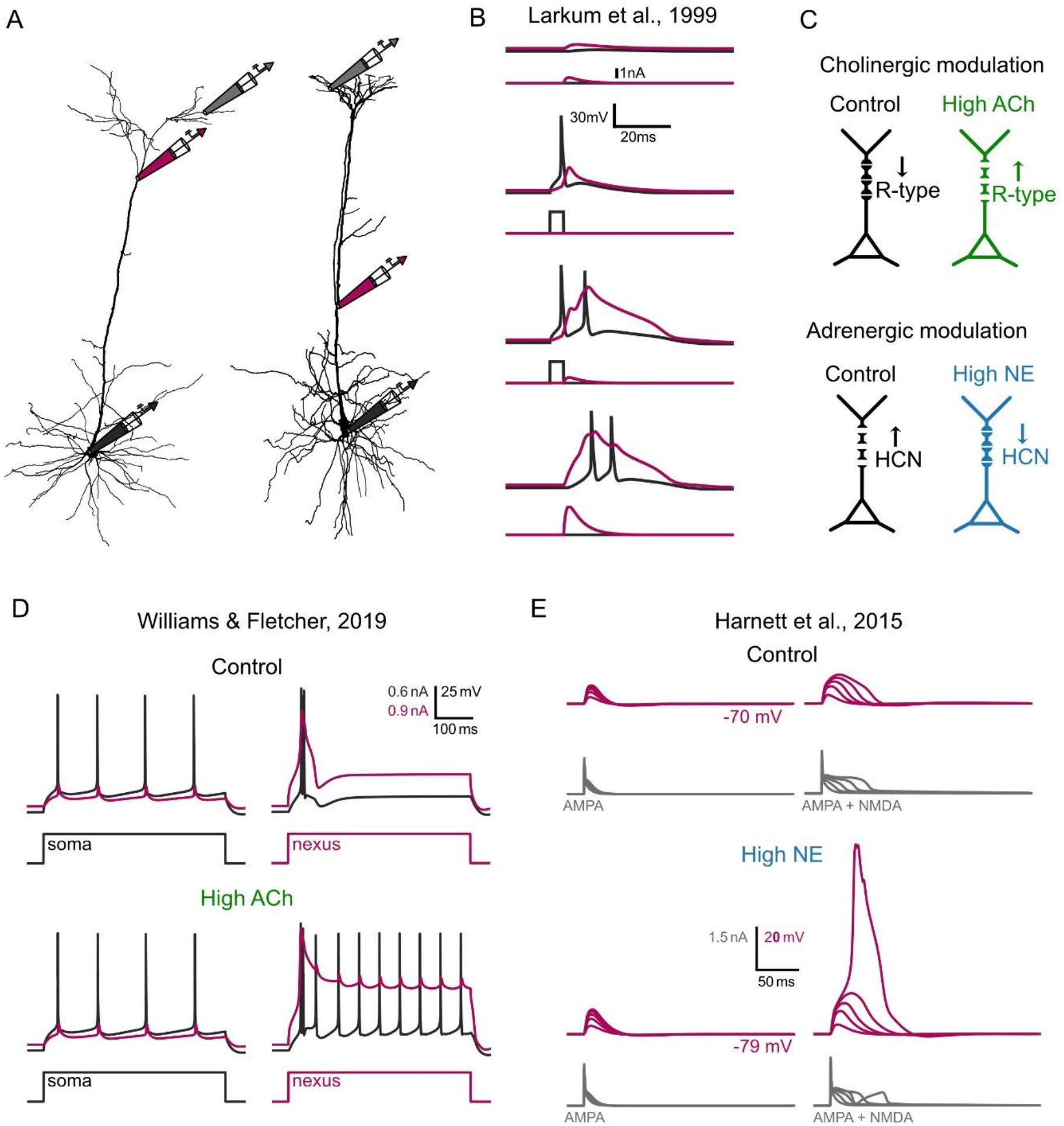
3-stage physiological validation of the heterogeneous L5PC model ensemble. **(A)** Two reconstructed layer 5 pyramidal neuron morphologies showing the three recording/stimulation sites used throughout B, D, E: soma (black), the apical trunk bifurcation (magenta), and a distal tuft branch (gray). **(B)** Larkum et al. (1999a): dendritic integration. A small current injection at the nexus produced a subthreshold local depolarization (top). A somatic current injection alone produced a single action potential accompanied by bAP (second row). Pairing the two stimuli triggered a dendritic Ca²⁺ spike at the nexus together with a burst of somatic action potentials (third row). A larger dendritic current injection alone was likewise sufficient to trigger a nexus Ca²⁺ spike and associated somatic burst (bottom row). **(C)** Schematic representation of the cholinergic and adrenergic modulation. Cholinergic modulation is simulated by increasing R-type conductance. Adrenergic modulation is simulated by shifting the HCN activation curve toward hyperpolarized values. **(D)** Williams and Fletcher (2019): cholinergic control of dendritic output. Under a fixed depolarizing current injection at the soma, spiking was unaffected by ACh level (left column). At the nexus, the same current injection evoked an initial, rapidly accommodating depolarization under control R-type conductance (top right), which was converted into a sustained, oscillating plateau potential with repetitive regenerative events when R-type conductance was increased to simulate high ACh (bottom right). **(E)** Harnett et al. (2015): Ih-dependent gating of tuft NMDA spikes. Synaptic conductance was activated at a distal tuft branch under control Ih (top) or reduced Ih simulating high NE (bottom). AMPA-receptor-mediated input alone produced a modestly larger nexus depolarization when Ih was reduced (left). Combined AMPA+NMDA input revealed that increasing synaptic conductance produced only a graded series of subthreshold responses, whereas with Ih reduced, the same conductance steps triggered a large, regenerative NMDA-spike-like event at the nexus (right).

Together, these steps establish a physiologically grounded yet heterogeneous ensemble of L5PC models, providing a platform for probing the interaction between cholinergic and noradrenergic modulation.

### Modeling in vivo dendritic Ca²⁺ dynamics from simultaneously recorded ACh or NE signals

The results above establish that our models reproduce canonical results of synaptic integration and neuromodulation under controlled stimulation. Neuromodulator levels in the awake cortex, however, are not static: ACh and NE fluctuate continuously on timescales of hundreds of milliseconds to tens of seconds (Reimer et al., 2016; Jing et al., 2020; Feng et al., 2024). We therefore asked whether driving the models with the measured time courses of ACh and NE reproduces the strength and timing of the coupling between neuromodulator level and dendritic calcium observed in vivo.

To characterize these dynamics, we recorded neuromodulator release and neuronal calcium simultaneously in awake mice using dual-color widefield imaging (Fig. 2A). In separate sessions, jRGECO1a was imaged simultaneously with either GRAB-ACh3.0 (Jing et al., 2020) or GRAB-NE3.1 (Feng et al., 2024) in the lower-limb somatosensory cortex (Fig. 2A, C, D, see also Rauscher et al., 2026). jRGECO1a was expressed under the Thy1 promoter in excitatory neurons (Methods). Because the sensitivity of widefield imaging declines sharply with depth due to light scattering and absorption (Tian et al., 2011), the jRGECO1a signal mostly reflects Ca²⁺ dynamics in the superficial cortical layer, which contains the apical tufts of both L5 and L2/3 pyramidal neurons.

**Figure 2:**
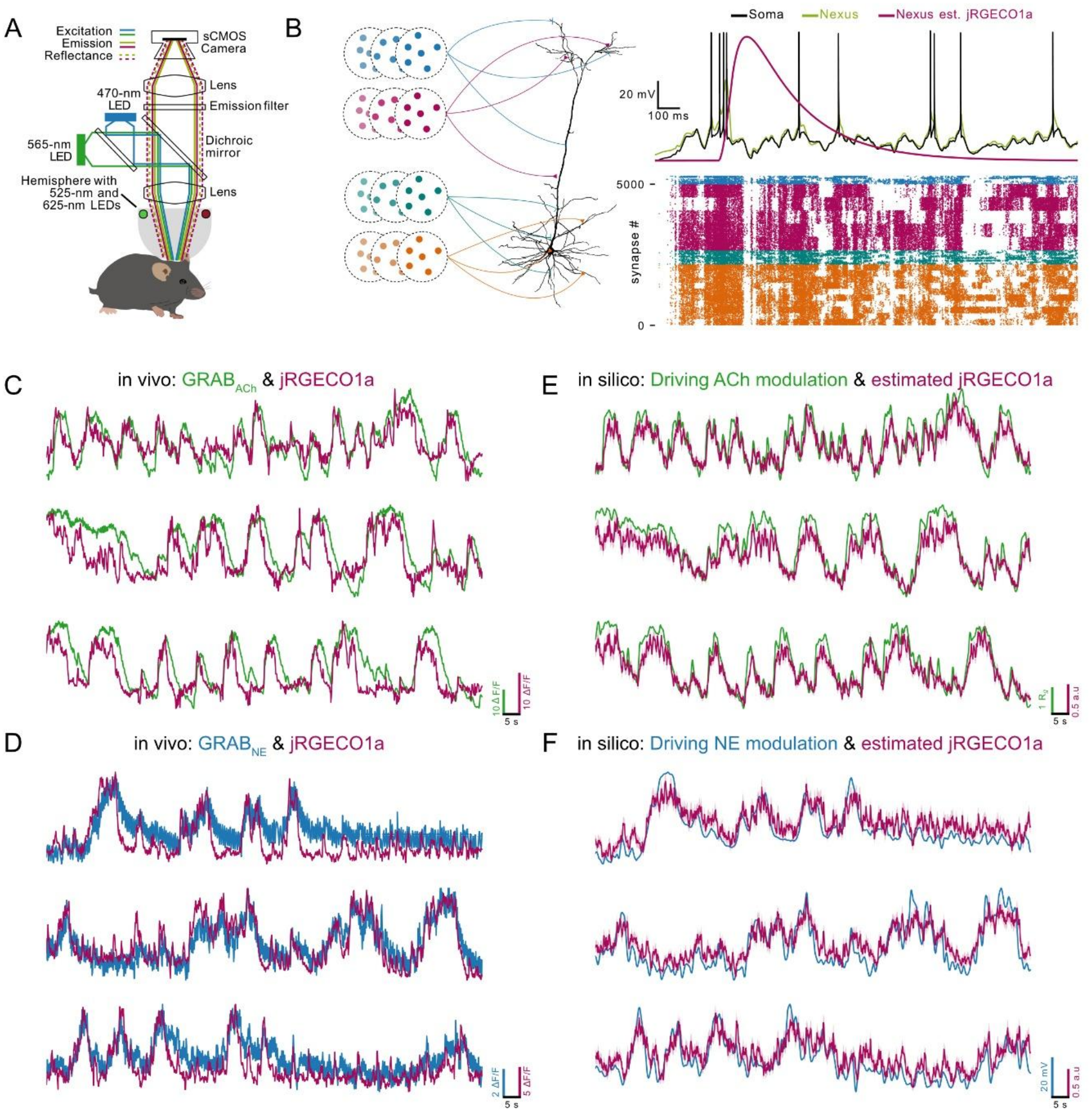
In vivo GRAB-ACh3.0/GRAB-NE3.1 imaging and its in silico reproduction by a naturalistic synaptic-drive model. **(A)** Dual-color widefield imaging setup. In separate sessions, GRAB-ACh3.0 or GRAB-NE3.1 was imaged simultaneously with jRGECO1a from the lower-limb somatosensory cortex of awake, head-fixed mice, using alternating 470 nm and 565 nm excitation, a dichroic mirror and emission filter, and an sCMOS camera; 525 nm and 625 nm reference LEDs at the base of the hemisphere provided reflectance correction (Doran et al., 2024). **(B)** The synaptic input model used to drive naturalistic activity. Left, schematic of the four broad synapse categories (excitatory basal, inhibitory somatic, excitatory apical, inhibitory apical). Right, example simulated traces from one model and stochastic-input repetition (soma, black; nexus, green; nexus Ca²⁺-spike events convolved with the jRGECO1a kernel, magenta), aligned above a raster of all 5,300 synaptic inputs over the same time window, colored by synapse category as in the left schematic. **(C)** In vivo GRAB-ACh3.0 (green) and simultaneously recorded jRGECO1a (magenta) fluorescence for three example trials. **(D)** In vivo GRAB-NE3.1 (blue) and simultaneously recorded jRGECO1a (magenta) fluorescence for three example trials. **(E)** In silico analog of (C): the deconvolved ACh trace used to drive the models (green) alongside the resulting estimated jRGECO1a signal (magenta, mean ± SEM across all eight driven models and their 40 stochastic-input repetitions each, each model normalized to its own baseline), for the same three example epochs quantified in Fig. S2. **(F)** In silico analog of (D): driving NE trace (blue) and estimated jRGECO1a (magenta), for the same three example epochs.

To simulate naturalistic cortical dynamics, we constructed an anatomically constrained synaptic input model comprising 4,500 excitatory and 800 inhibitory synapses distributed across all segments of the model (Fig. 2B). These synapses were driven by Poisson-process spike trains with fluctuating, partially correlated, rates to reproduce the alternating highly active (UP) and quiescent (DOWN) network states characteristic of in vivo cortical activity. To ensure realistic baseline behavior before neuromodulation, we independently tuned each model’s synaptic drive to match six established in vivo physiological benchmarks for layer 5 neurons. We optimized the input parameters to reproduce target ranges for UP- and DOWN-state mean somatic voltage, UP-state voltage variability, overall and UP-state firing rates, and the frequency of dendritic Ca²⁺ plateau events. This fitting procedure successfully yielded robust in vivo-like baseline activity in all 37 retained models (see Methods for detailed network architecture and parameter fitting). Synapse locations and the parameters of the input statistics were fixed for each model, whereas each stochastic-input repetition received its own sequence of UP and DOWN states, rate fluctuations and presynaptic spike trains.

To simulate ACh and NE dynamics, we used the recorded GRAB sensor data. Because the fluorescence recorded from a GRAB sensor reflects both the underlying neurotransmitter concentration and the sensor’s own binding/unbinding kinetics, we applied a deconvolution filter to the raw signals to recover an estimate of the true moment-to-moment neurotransmitter release. We then used these kinetically corrected traces as the "driving ACh/NE modulation" signals in our simulations (Fig. 2E–F; see Methods for detailed deconvolution procedures; the synaptic input was generated independently of the neuromodulator time course and was not affected by it). We then fed the deconvolved ACh and NE traces directly into the models, rescaled onto a fixed physiological driving range (apical R-type conductance scale, 0.1–3.5, for ACh; Ih activation shift, +20 to −25 mV, for NE), across 40 independent stochastic-input repetitions per model, with different input realizations for every model. From the dendritic Ca²⁺ spikes recorded at the nexus, we computed an estimated jRGECO1a trace by convolving the time course of Ca²⁺-spike events with a kinetic kernel matched to jRGECO1a’s reported rise and decay time constants (τ_rise_ = 65 ms, τ_decay_ = 250 ms), giving a like-for-like comparison between simulated and recorded fluorescence. We used nexus Ca²⁺ spikes rather than the calcium concentration in a single tuft branch because the widefield jRGECO1a signal pools the apical tufts of many neurons (Methods; Fig. S3). Because simulating this anatomically detailed synaptic drive is computationally demanding, we could not use it across the full validated ensemble. We therefore randomly selected eight of the 37 fitted models for the GRAB-driving simulations, four from each morphological reconstruction.

Driving the models with these naturalistic, continuously fluctuating neuromodulator traces reproduced the coupling between neuromodulator level and dendritic calcium seen in vivo (Fig. 2C–F). For three examples per neuromodulator, we computed the peak cross-correlation between the neuromodulator trace and its paired calcium signal, both in vivo (real GRAB and jRGECO1a, single trials) and in silico (the driving trace and the estimated jRGECO1a trace, averaged across all eight models and their 40 stochastic-input repetitions each, with each model’s trace normalized to its own baseline so that all models contributed equally). For both acetylcholine and norepinephrine, the peak cross-correlation between the neuromodulator trace and its paired calcium signal was strong and significantly exceeded chance levels in both real (r = 0.72–0.85) and simulated data (r = 0.88–0.95; Fig. S2). Two exceptions were models in which NE had little effect on the dendritic Ca²⁺-spike rate (Fig. S2). The in silico calcium signal lagged the neuromodulator driving signal by 0.2–0.5 s, whereas in vivo it preceded the GRAB signal by 0.1–0.6 s. This difference is expected because in vivo the GRAB sensors respond more slowly than jRGECO1a, which delays the measured neuromodulator signal relative to the underlying release. Consistent with this, when the in silico calcium signal was compared with the raw in vivo GRAB recording of the same epoch, it preceded it by 0.2–0.6 s, matching the in vivo results. Together, these results indicate that the mechanisms established under controlled stimulation in Figure 1, R-type-mediated cholinergic gating of dendritic plateau amplitude and Ih-mediated noradrenergic gating of dendritic event probability, are sufficient to produce the coupling observed under natural, continuously fluctuating conditions in awake cortex.

### Neuromodulation shifts the threshold of sensory-evoked dendritic Ca²⁺ spikes

Recent studies have shown that synaptic integration in the apical tuft of layer 5 pyramidal cells plays a major role in a somatosensory detection task in the mouse (Takahashi et al., 2016, 2020). Whisker deflections engage a spatially distributed, anatomically organized synaptic barrage that activates both the somatic and distal dendritic regions, engaging nonlinear interactions that are causally related to the mouse behavior. As these nonlinear interactions are subject to neuromodulation, we set out to explore the potential effects of neuromodulation on perceptual behavior. We extended our model to receive a full anatomically and functionally constrained input and implemented a virtual whisker deflection of increasing amplitude as used in (Takahashi et al., 2016, 2020). The input pathway to the neuron incorporated the thalamocortical (VPM) and intracortical (L2–L6) inputs, using the framework’s experimentally derived presynaptic population geometry and connectivity (∼26,000 synapses across roughly 180 anatomically distinct presynaptic cell types; Bast et al., 2024, 2025; Methods). The model (Fig. 3A–C) simulated the neuron’s response to baseline synaptic activity followed by brief principal whisker stimulation of varied amplitudes (Methods). We followed the network-activation protocol of Bast et al. (2025) and applied it to all 37 validated models, each embedded at the center of the C2 column. Each model was simulated using two settings identified by Bast et al. (2025) as consistent with in vivo activity. Thirty trials were conducted for each combination of setting, neuromodulatory state, and stimulus strength (Methods). Figure 3A–C depicts the activation patterns in three time frames during the simulation, before, during and after the whisker deflection. Each dot represents an active presynaptic neuron, color coded by its origin cell type (VPM and local cortical circuit). The recruited presynaptic populations drove the activity in the neuron. Following Takahashi et al. (2016), we recorded Ca²⁺ traces in the apical dendrites of the model as a function of time for increasing stimulus strengths. Across individual trials, there was a graded, probabilistic relationship between stimulus strength and the occurrence of a dendritic Ca²⁺ spike at the nexus, with weak stimuli rarely evoking one and strong stimuli doing so on most trials (Fig. 3D). We classified each trial by whether it contained a sensory-evoked dendritic Ca²⁺ spike beginning within 30 ms of the first evoked synaptic input (Methods). We computed the probability of a Ca²⁺ spike as a function of stimulus strength. In agreement with the experimental results, we find a broadly sigmoidal relationship: the response changes little at low input values, increases approximately linearly over an intermediate range, and gradually approaches saturation at high input values (Fig. 3E brown curve). Our models reproduce the graded relationship between stimulus strength and dendritic Ca²⁺ spikes that underlies this psychometric curve. This stimulus-response curve is the direct computational analog of the behavioral psychometric curve described by Takahashi et al. (2016). We next looked at the effect of neuromodulation on this function. We computed the stimulus-Ca²⁺ response curve for each ACh-NE combination (Fig. 3E). The results show that this relationship was systematically reshaped by neuromodulatory state (Fig. 3E, F), predicting that changes in neuromodulatory state shift the perceptual detection threshold. To compare conditions, we quantified how far each condition shifted the neurometric curve along the stimulus axis relative to control. For each network configuration, we fitted the curves of all conditions with a common slope and took the horizontal displacement of each condition’s curve from the control curve as its threshold shift, in units of stimulus strength (negative values indicate that weaker stimuli suffice, i.e. higher sensitivity).

**Figure 3:**
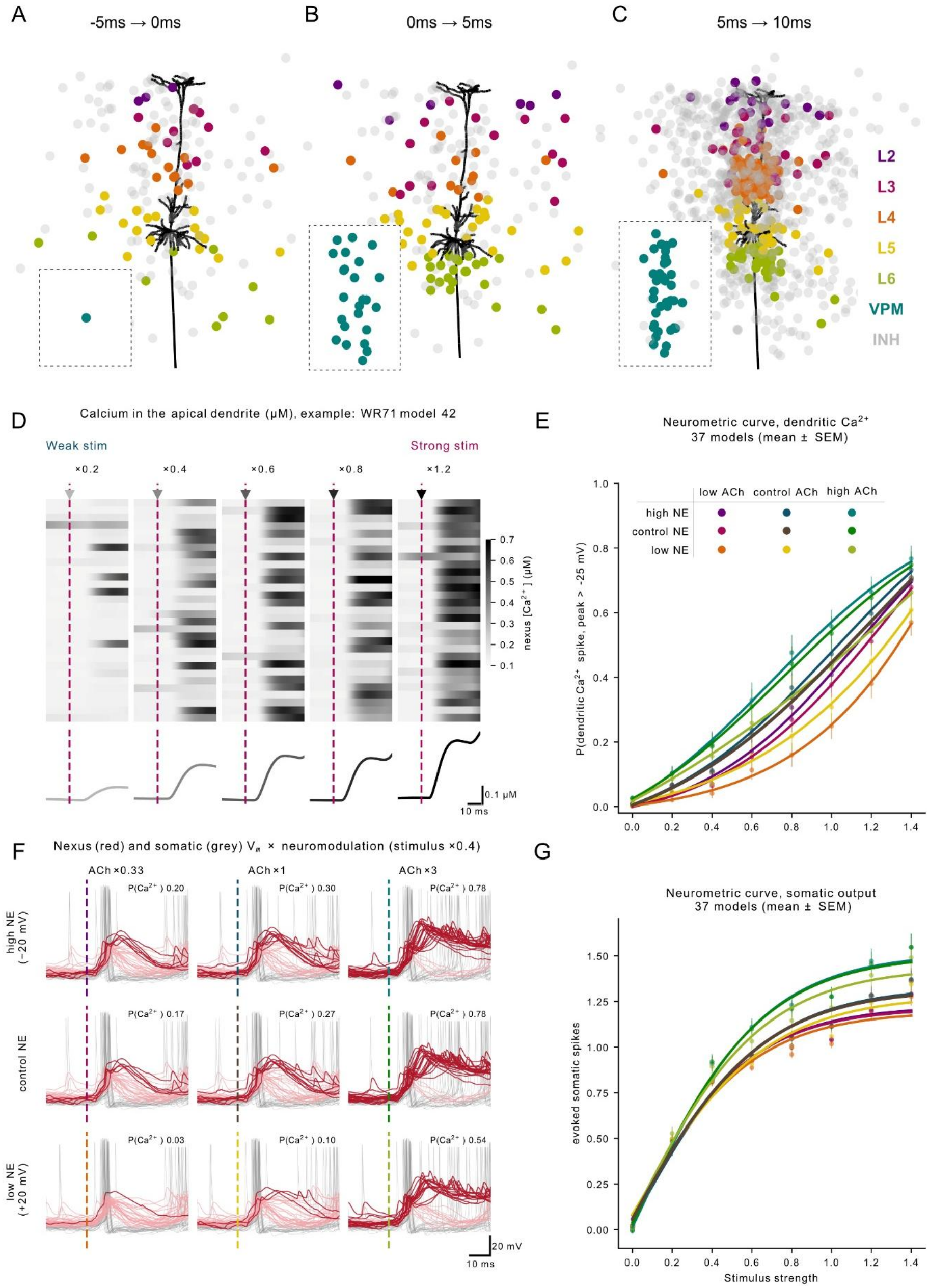
Neuromodulation reshapes the psychometric-like sensitivity of the dendrite to a simulated whisker deflection. **(A–C)** Spatiotemporal recruitment of presynaptic populations onto the reconstructed dendritic arbor following a simulated whisker deflection, shown in three successive 5 ms windows relative to stimulus onset: **(A)** −5 to 0 ms, **(B)** 0 to 5 ms, **(C)** 5 to 10 ms. Colored dots mark active presynaptic somata by population (L2, L3, L4, L5, L6, VPM, inhibitory). **(D)** Nexus Ca²⁺ concentration across single trials (heatmaps, one row per trial) of an example model (morphology 2, model 42) for five stimulus strengths (×0.2, 0.4, 0.6, 0.8 and 1.2), weak to strong, in the control condition, with the trial-averaged trace shown below each heatmap; dashed line, first evoked synaptic input (time 0). **(E)** Neurometric curves for dendritic Ca²⁺: probability of a sensory-evoked Ca²⁺ spike as a function of stimulus strength for the nine ACh × NE conditions (colors as in the key), mean ± SEM over the 37 models (the two network configurations of each model averaged), with four-parameter logistic fits. **(F)** Nexus (red; dark, trials with a sensory-evoked Ca²⁺ spike; light, without) and somatic (gray) membrane potential of all trials of the example model in (D) at stimulus ×0.4, for the full 3 × 3 grid of ACh (columns: ×0.33, ×1, ×3) and NE (rows: high NE, Ih shift −20 mV; control; low NE, +20 mV). The fraction of trials with a Ca²⁺ spike is given in each panel; dashed lines, first evoked input, colored by condition. **(G)** Neurometric curves for somatic output: somatic spikes 0–41 ms after the first evoked input minus the expected number of spontaneous spikes, mean ± SEM over the 37 models, with four-parameter logistic fits.

Increasing ACh lowered the threshold (median shift −0.17; 34 of 37 models), and decreasing it raised the threshold (+0.09; 35 of 37 models). High NE lowered the threshold only slightly but consistently (−0.03; 35 of 37 models), whereas low NE raised it markedly (+0.19; all 37 models). The effects of the two modulators added: the most sensitive state was jointly elevated ACh and NE (−0.20; 36 of 37 models), the least sensitive was jointly reduced ACh and NE (+0.28; all 37 models). The interaction terms were small and not significant (all |median| ≤ 0.02). These effects held in both morphologies, although baseline dendritic excitability differed between them: at the control stimulus strength, a Ca²⁺ spike occurred on 31% of trials in morphology 1 and on 75% in morphology 2 (Fig. S4A, B). In contrast, the number of evoked somatic spikes changed much less (Fig. 3G): elevated ACh added a median of 0.08 evoked spikes across stimulus strengths (29 of 37 models), mostly in morphology 2 (0.29 spikes; all 11 models), and NE had little effect (Fig. S4C, D).

Because dendritic Ca²⁺ spikes in L5PCs are associated with somatic bursts (Larkum et al., 1999a; Bast et al., 2025), we next asked how neuromodulation affected the type of somatic response. We classified each response in the first 41 ms as a single action potential or a burst of two, or of three or more, action potentials (Methods). The response type was tightly linked to the dendritic response: in the control condition, a Ca²⁺ spike accompanied 27% of single-spike responses but 71% of two-spike and 94% of three-or-more-spike responses (mean over models, all stimulus strengths), the same ordering as predicted by Bast et al. (2025) in the absence of neuromodulation. Conversely, when a Ca²⁺ spike occurred, the soma fired a burst in 43% of responses, compared with 7% without one. Neuromodulation shifted this coupling: elevated ACh increased the fraction of responses that were bursts from 20% to 33% (two spikes, from 18% to 26%; three or more, from 2% to 7%) and the probability that a Ca²⁺ spike was accompanied by a burst from 43% to 59%, whereas reduced ACh lowered both (16% and 37%). NE changed mainly how often Ca²⁺ spikes occurred rather than the composition of the responses. This indicates that neuromodulatory state controls the threshold of the dendrite’s response to a graded sensory input, and with it the conversion of single somatic spikes into bursts, providing a candidate cellular mechanism by which neuromodulatory state could shift perceptual sensitivity to weak somatosensory stimuli, extending the causal link established by Takahashi et al. (2016, 2020) from a fixed dendritic state to one under dynamic neuromodulatory control. In the following sections, we identify the dendritic mechanisms behind these effects (Fig. 4) and show that they also govern ongoing dendritic and somatic activity under naturalistic synaptic drive (Fig. 5).

**Figure 4:**
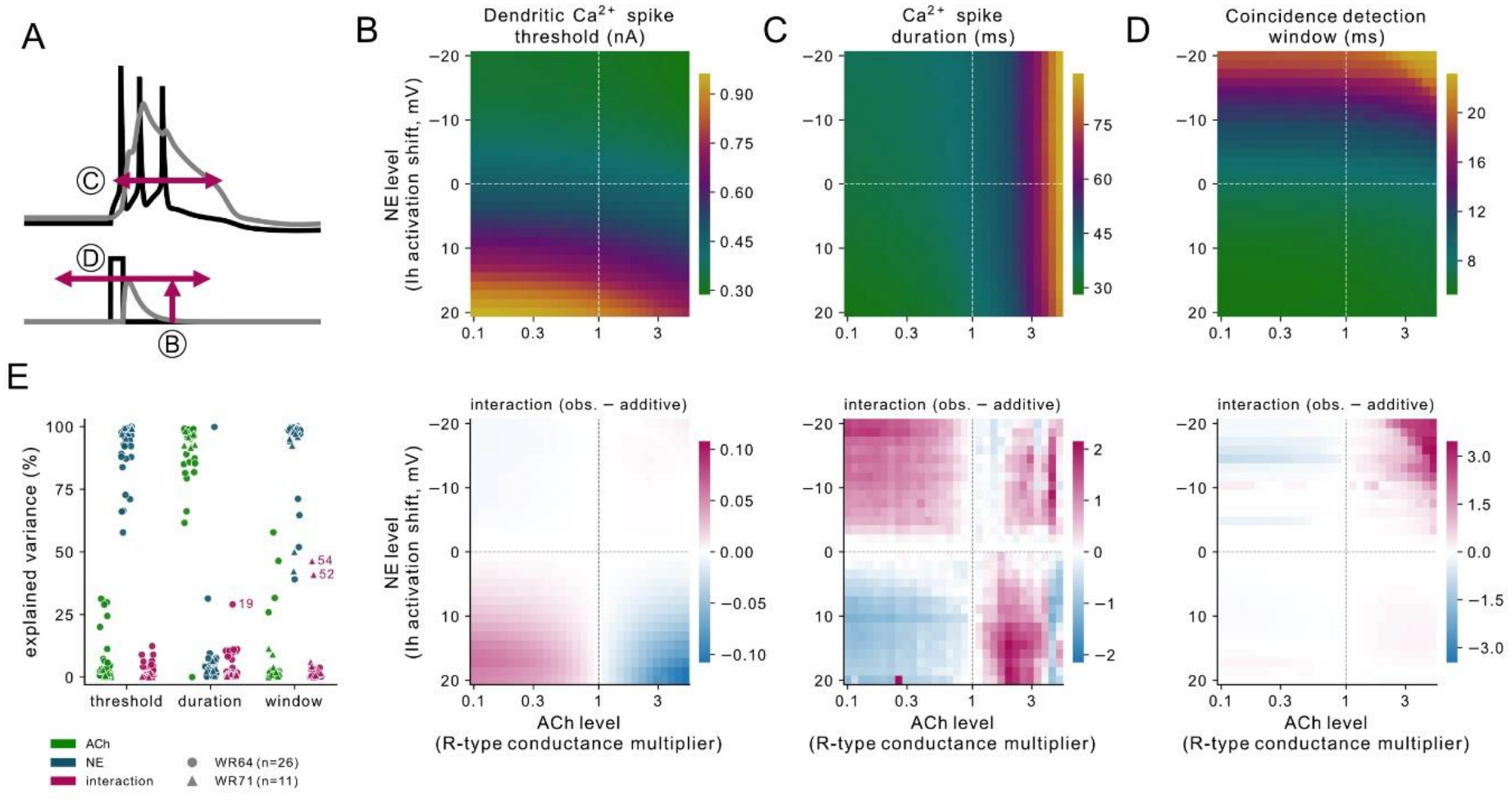
ACh and NE act on separable components of the dendritic Ca²⁺ spike. **(A)** Schematic of each of the three downstream measures: the dendritic current threshold, the Ca²⁺-spike duration, and the coincidence-detection window, from a representative BAC-firing voltage and current trace. **(B)** Dendritic Ca²⁺-spike threshold (nA), averaged across 37 validated models, as a function of ACh level (R-type conductance scale, x-axis, log-spaced) and NE level (Ih activation shift, y-axis). Bottom row: the ACh × NE interaction surface (observed minus additive prediction) for the same measure. **(C)** As in **(B)**, for Ca²⁺-spike duration (ms). **(D)** As in **(B)**, for the width of the somato-dendritic coincidence-detection window (ms). **(E)** Variance in each measure explained by ACh, NE, and their interaction (two-way η² variance decomposition), one dot per model (circles, morphology 1 (WR64); triangles, morphology 2 (WR71)). NE dominates threshold and coincidence-window variance; ACh dominates duration variance; interaction terms are small at the population level, with two models (52, 54) showing a substantially larger interaction specific to the coincidence window.

**Figure 5:**
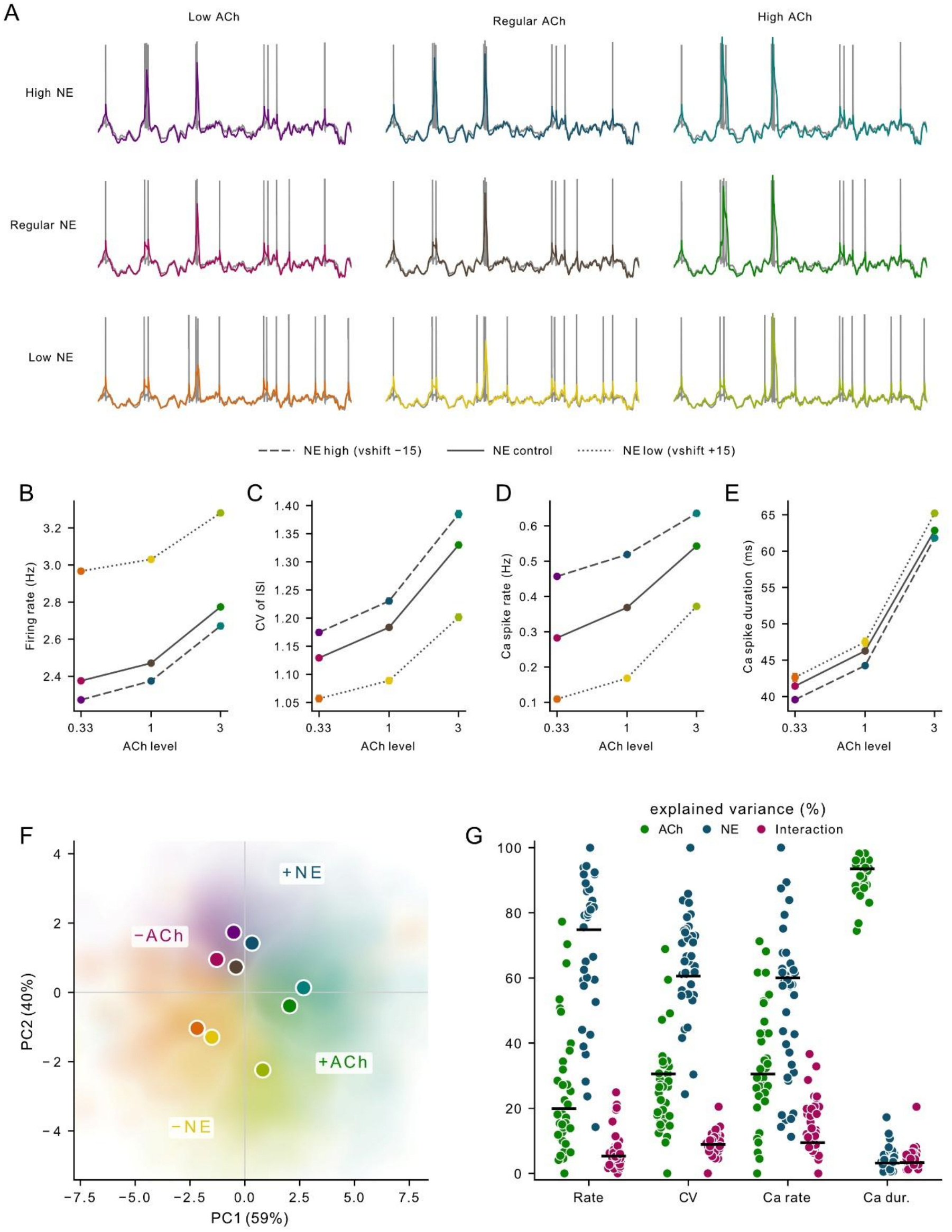
Interaction of ACh and NE on synaptic integration under in vivo-like conditions. (A) Representative somatic (gray) and nexus (colored) membrane potential traces from a single model–seed pair across the full 3 × 3 ACh × NE factorial grid. Columns increase ACh left to right; rows increase NE bottom to top. **(B–E)** Four summary metrics as a function of ACh level (x-axis, log-spaced) and NE level (line style: dotted = low NE, solid = control, dashed = high NE), within-subject (Cousineau–Morey) means ± SEM (n = 1,221–1,278 subjects; SEMs are smaller than the markers): **(B)** somatic firing rate, **(C)** coefficient of variation (CV) of the interspike interval, **(D)** dendritic Ca²⁺-spike rate, **(E)** mean Ca²⁺-spike duration. **(F)** Principal component analysis of the nine condition means (each metric expressed as a delta from control, standardized by its own SD), showing the nine condition means with 95% bootstrap confidence intervals (2,000 resamples). Individual-trial projections are shown as a density cloud colored by condition; labels mark the directions of increasing (+) and decreasing (-) ACh and NE. **(G)** Fraction of each metric’s condition-to-condition variance attributable to ACh, NE, and their interaction (balanced two-way sum-of-squares decomposition), one dot per model (duration available for 26 of 37 models). Black ticks mark the pooled, seed- and model-weighted fraction.

### Joint effects of ACh and NE on the dendritic Ca²⁺ spike

To identify the dendritic mechanisms underlying these effects, we turned to a simpler, in vitro-like controlled stimulation protocol. To determine whether cholinergic and adrenergic neuromodulation act synergistically or independently on dendritic coincidence detection, we simulated the BAC (back propagation activated Ca²⁺, Fig. 4A) firing mechanism across a fully crossed grid of 30 ACh levels (R-type Ca²⁺ conductance scale factor, 0.1–5.0, log-spaced) × 30 NE levels (Ih activation shift, −20 to +20 mV), for three characteristics of the dendritic Ca²⁺ spike: the dendritic current threshold required to trigger the Ca²⁺ spike (Fig. 4B), its duration (Fig. 4C), and the width of the somato-dendritic timing window over which coincidence detection succeeds (Fig. 4D; see also Larkum et al., 1999a, their Fig. 2). This analysis used all 37 validated models. At each of the 900 grid points, we recalibrated the somatic and dendritic current thresholds independently by binary search rather than fixing them at a single baseline value, so each measure reflects the cell’s operating point under that specific combination of neuromodulatory tone (Methods). This recalibration mattered because NE also shifted the somatic operating point, in the opposite direction to its effect on the dendrite: the somatic current threshold increased with NE in every model (model mean: 0.89 nA at +20 mV, 1.53 nA at 0 mV and 2.06 nA at −20 mV), whereas ACh left it unchanged.

Across these 37 models, each of the three readouts was overwhelmingly governed by a single modulator: NE accounted for 96.8% of the variance in threshold and 98.0% of the variance in coincidence-detection window, while ACh accounted for 98.7% of the variance in spike duration (two-way η² variance decomposition; Fig. 4E). Increasing NE (a more negative Ih activation shift) lowered the dendritic current threshold (model mean: 0.45 nA at baseline, 0.32 nA at −20 mV and 0.89 nA at +20 mV) and widened the coincidence-detection window (7.8, 19.6 and 5.5 ms, respectively), whereas increasing ACh prolonged the Ca²⁺ spike (40.5 ms at baseline, 87.7 ms at 5× and 33.3 ms at 0.1×) with little effect on its threshold or coincidence window (Fig. 4B–D). Each of these effects had the same direction in all 37 models. The ACh × NE interaction term was correspondingly small for all three measures (threshold: 1.1%; duration: 0.1%; window: 0.7%), indicating that, at the population level, the two neuromodulators act on largely separable aspects of the dendritic Ca²⁺ spike rather than gating one another. This near-additivity also means that the effect of each neuromodulator can be examined while the other is held at baseline, as in the GRAB-driven simulations (Fig. 2). This population-level additivity was not perfectly uniform across models. While most of the 37 models showed interaction fractions below ∼10% on every measure (28 of 37), two models (52 and 54) showed substantially larger interaction terms specifically for the coincidence-detection window (40.9% and 46.3% of variance, respectively; Fig. 4E, individual points), and one model (19) showed a moderate interaction for spike duration (29.0%). This elevated interaction was concentrated at the joint extreme of the grid (maximal ACh and maximal NE) and was attributable to that single corner of parameter space (restricting the analysis to ACh levels below ∼2× reduced the interaction fraction in these two models to 1.4% and 2.9%). In this corner, the backpropagating somatic AP alone was sufficient to trigger the dendritic Ca²⁺ spike, so the coincidence window extended across the entire range of timings tested. The same two models showed near-additive behavior for spike duration (0.9% and 1.0%), indicating that this synergy is not a general property of these cells but is specific to how strongly ACh and NE jointly shape the coincidence window.

### ACh and NE effects on neuron dynamics under naturalistic synaptic drive

Although we detected no significant interaction between ACh and NE effects on dendritic excitability under the artificial BAC protocol, we wanted to investigate their collaborative influence on single-neuron dynamics under naturalistic synaptic activity. To do so, we employed the same simulation strategy used in Figure 2. We simulated a 3 × 3 grid of ACh (with conductance levels of ×0.33, ×1 and ×3 baseline R-type conductance) and NE (with voltage shifts of +15, 0, and −15 mV applied to Ih activation, where more negative values indicate higher NE levels). This was done across all 37 models used in Figure 4, with 35 different stochastic-input seeds per model. We kept synaptic input consistent across all nine conditions for each model–seed pair so responses within a subject could be directly compared.

Representative traces (Fig. 5A) illustrate this experimental design for a single model–seed pair. The somatic membrane potential is depicted in gray, while the nexus membrane potential is colored by condition, all over the same matched 2.5-second window. The columns represent increasing levels of ACh from left to right, and the rows represent increasing levels of NE from bottom to top, following the same color map used throughout the paper. From each trial, we extracted four summary metrics: somatic firing rate, coefficient of variation (CV) of the interspike interval (ISI), dendritic Ca²⁺-spike rate, and mean Ca²⁺-spike duration. Across all four metrics, elevating acetylcholine levels drove a monotonic increase (Fig. 5B–E). In contrast, the effects of norepinephrine were distinct and metric-specific: increasing NE increased both the burstiness of the soma (CV) and the rate of dendritic Ca²⁺-spikes, but suppressed the overall somatic firing rate and shortened the duration of the Ca²⁺-spikes.

To test whether acetylcholine and norepinephrine combine additively, we evaluated their interaction when both were simultaneously elevated. We found that their interaction was metric-specific rather than uniformly supra- or sub-additive. Specifically, Ca²⁺-spike duration exhibited a weak but significant supra-additive interaction (mean +1.4 ms above the additive prediction, 95% CI [1.0, 1.7], p < 0.0001). Conversely, Ca²⁺-spike rate showed a weak but significant sub-additive interaction (mean −0.057 Hz below the additive prediction, 95% CI [−0.069, −0.046], p < 0.0001). Somatic firing rate and CV showed no significant interactions after correcting for multiple comparisons. Together, this indicates that ACh and NE gate distinct components of dendritic Ca²⁺ dynamics in fundamentally different ways: their joint effect on the duration of a Ca²⁺ spike synergistically exceeds what either modulator produces alone, whereas their joint effect on spike frequency falls short of it.

To visualize the full nine-condition response pattern as a single low-dimensional map, we performed PCA on the 9 × 4 matrix of condition means (Fig. 5F). We then projected individual trials onto the resulting fixed axes to show the underlying spread as a density cloud, using only the complete-case subset of trials with all four metrics finite. The first two components jointly capture the bulk of the between-condition structure (PC1 59%, PC2 40%), and ACh and NE displace the nine conditions along two distinct directions, so that the conditions form a near-parallelogram lattice.

Finally, to show how much of each metric’s condition-to-condition variance is attributable to ACh alone, NE alone, or their interaction, we decomposed the 3 × 3 (ACh × NE) table for each of the four metrics using a balanced two-way sum-of-squares decomposition (row effect = ACh, column effect = NE, residual = interaction), computed independently for each of the 37 models (Fig. 5G). Firing rate and CV of ISI were NE-dominated with a modest ACh contribution (firing rate: ACh 19.9%, NE 74.8%, interaction 5.3%; CV: ACh 30.6%, NE 60.5%, interaction 8.9%); Ca²⁺-spike rate was similarly NE-dominated (ACh 30.5%, NE 60.0%, interaction 9.4%); and Ca²⁺-spike duration was almost entirely explained by ACh (93.5%, versus NE 3.2% and interaction 3.3%), consistent with ACh’s direct action on the R-type conductance that shapes Ca²⁺-spike kinetics, versus NE’s action on Ih, which more directly governs excitability and firing pattern. Ca²⁺-spike duration yields data for only 26 of the 37 models, as 11 models (1, 3, 4, 6, 8, 18, 19, 20, 21, 24, 28) lack a complete 3 × 3 grid of finite duration values under this within-subject requirement.

## Discussion

In this study, we combined in vivo imaging of Ca²⁺ and acetylcholine (ACh) or norepinephrine (NE) with biophysically detailed modeling to investigate how ACh and NE jointly regulate dendritic integration in layer 5 pyramidal neurons. Our principal finding is that neuromodulatory state dynamically controls dendritic excitability. Across an ensemble of 37 diverse models, we found that NE and ACh regulate partly separable features of apical dendritic Ca²⁺ activity. Specifically, NE predominantly controls the threshold for initiating a dendritic Ca²⁺ spike and the temporal window for somato-dendritic coincidence detection, whereas ACh primarily governs Ca²⁺-spike duration. Under sensory drive, these effects shifted the threshold at which whisker input recruited dendritic Ca²⁺ spikes, and under naturalistic synaptic input they reshaped spontaneous dendritic event rates and somatic firing patterns. Thus, concurrent cholinergic and noradrenergic activity may not simply move pyramidal neurons along a single excitability axis. Instead, it may independently regulate whether dendritic events occur, how long they persist, and how effectively they influence neuronal output, and potentially synaptic plasticity.

These dendritic effects are predicted to have direct consequences for sensory processing. When we drove the models with simulated whisker deflections, elevated ACh, and to a lesser extent elevated NE, lowered the stimulus strength required to evoke a dendritic Ca²⁺ spike, whereas reducing either modulator raised it. Co-elevation of both produced the most sensitive dendritic state, consistently across all 37 models. Somatic output was affected but to a lesser degree: elevated ACh added few evoked spikes, but converted more single-spike responses into bursts, reflecting the tight coupling between dendritic Ca²⁺ spikes and somatic bursts. While at the single neuron level this effect might seem small, at the population level it might be strong enough to drive behavior. Neuromodulation may therefore change the form of a neuron’s response to a sensory input more than its magnitude. Because apical dendritic activity in somatosensory cortex is causally linked to perceptual detection (Takahashi et al., 2016, 2020), these results suggest a cellular mechanism through which behavioral state, such as attention, could alter the detection of weak sensory signals. The simulated neurometric function, however, is not a psychometric curve. Establishing a direct link to perception will require simultaneous measurement or manipulation of neuromodulator release, dendritic activity and behavioral performance (Kuchibhotla et al., 2017; Breton-Provencher et al., 2022; Su et al., 2026).

The separation between the effects of ACh and NE follows from the different conductances they target. Cholinergic modulation increased R-type Ca²⁺ conductance, which contributes directly to the regenerative current underlying the dendritic plateau, and therefore acted most strongly once a Ca²⁺ spike had been initiated, prolonging it. Noradrenergic modulation shifted HCN-channel activation toward more hyperpolarized potentials. Because Ih contributes to the electrical compartmentalization of the apical dendrite, its reduction increased the responsiveness of the tuft and lowered the input required to recruit regenerative activity. In the BAC protocol, NE therefore controlled access to the regenerative dendritic state, and ACh its persistence. Under sensory drive, however, ACh lowered the threshold more strongly than NE. A key difference between the two simulation types is inhibition. In the BAC protocol, the dendrite is depolarized by current injection without synaptic inhibition, whereas during sensory stimulation excitation arrives together with inhibition, which can curtail a depolarization before it becomes regenerative. Under these conditions, the additional regenerative current recruited by ACh may determine whether a depolarization develops into a full Ca²⁺ spike. Dendritic excitability measured in isolation may therefore not predict how neuromodulation acts under in vivo-like conditions.

Neuromodulation also reshaped ongoing activity in the absence of a sensory stimulus, and here the two modulators acted in qualitatively different ways. Under naturalistic synaptic input, elevating ACh increased all four measures we examined: somatic firing rate and irregularity, and dendritic Ca²⁺-event rate and duration. It also accounted for almost all changes in Ca²⁺-spike duration, consistent with its direct action on the regenerative R-type current. NE, by contrast, dissociated the dendrite from the soma: it made dendritic Ca²⁺ events more frequent but shorter, and somatic spiking more irregular but less frequent. Dendritic excitability therefore cannot be inferred from somatic firing alone. A likely reason is that suppressing Ih has two consequences: it facilitates regenerative events in the tuft, but it also removes a depolarizing current and alters how dendritic activity propagates to the soma. Because ACh and NE displaced activity along distinct directions, together they span a two-dimensional space of activity states rather than a single excitability axis. Within this space, the two modulators combined largely, but not entirely, additively. Under naturalistic drive, their joint effect was supra-additive for Ca²⁺-spike duration and sub-additive for event rate, although interactions explained only a small fraction of the variance across conditions. In the BAC protocol, two models showed appreciable interactions in the coincidence-detection window when both modulators were high. Interactions may therefore emerge near the boundary of regenerative activity, where voltage-gated conductances act most nonlinearly.

Driving the models with neuromodulator dynamics derived from GRAB-ACh3.0 and GRAB-NE3.1 recordings reproduced the observed coupling between neuromodulator signals and cortical Ca²⁺ activity. This shows that modulation of R-type or HCN channels is sufficient to generate the coupling seen in vivo. However, it does not show that these channels are the only source of the coupling. Neuromodulator release and cortical Ca²⁺ activity both covary with locomotion, arousal and network state, and the widefield signal also includes the apical tufts of layer 2/3 neurons. The match is therefore best viewed as a consistency test, which imaging in mice that express the Ca²⁺ indicator only in layer 5 neurons (e.g., Rbp4-Cre) could sharpen. Part of this coupling may also arise through actions our model omits. We isolated the postsynaptic, dendritic effects of ACh and NE, each acting through a single conductance, and held the neuron’s synaptic input fixed. In vivo, both modulators act through multiple receptors and also reshape the network activity that drives the dendrite, including thalamocortical input (Suzuki and Larkum, 2020) and inhibition (Chen et al., 2015; Kuchibhotla et al., 2017; Yaeger et al., 2019; Gupta et al., 2026). This matters particularly for sensory responses: if, as we propose, inhibition determines how strongly each modulator shifts the Ca²⁺-spike threshold, then neuromodulatory effects on interneurons could amplify or counteract the dendritic effects described here.

Both caveats point to clear experimental tests. Dendritic recordings during combined cholinergic and noradrenergic stimulation, with and without synaptic inhibition, could test whether Ca²⁺-spike threshold and duration are independently regulated and whether inhibition shifts the balance between the two modulators. Receptor- or channel-specific perturbations could test whether CaV2.3 and HCN channels account for this separation, and the models predict the strongest nonlinear interactions at high co-modulatory tone. In vivo, imaging neuromodulator release and L5 dendritic activity during a whisker-detection task, combined with manipulation of basal-forebrain or locus coeruleus projections, could test whether neuromodulatory tone shifts the threshold for dendritic Ca²⁺ spikes and somatic bursts as predicted.

Together, our results support a view in which cholinergic and noradrenergic systems provide complementary control of active dendritic computation. Rather than producing interchangeable increases in excitability, they regulate different properties of the dendritic Ca²⁺ spike and thereby reshape how layer 5 pyramidal neurons integrate contextual and sensory input. This division of labor offers a potential cellular basis for the flexible regulation of cortical processing across changes in arousal, attention, and behavioral engagement. By setting the threshold at which sensory input recruits dendritic Ca²⁺ spikes and somatic bursts, this control could allow behavioral state to tune perceptual sensitivity to weak stimuli, which is essential during perceptual learning, while also creating favorable conditions for synaptic plasticity to facilitate and consolidate learning.

## Data and code availability

The data and code supporting the findings of this study will be made publicly available upon publication of the manuscript.

## Acknowledgements

We thank all the members of the London lab for fruitful discussions and valuable feedback. This work was supported by the Israel Science Foundation (1331/23 ML), U.S.-Israel Binational Science Foundation (2023104, ML and AD), Gatsby Charitable Foundation (gatsby.org.uk), Max Planck Institute for Neurobiology of Behavior – caesar (MO), the Vrije Universiteit Amsterdam (MO), the Sectorplan Bèta en Techniek by the Dutch Ministry of Education, Culture and Science (MO), the European Research Council grants 633428 and 101069192 (MO), Deutsche Forschungsgemeinschaft grants SFB 1089 and SPP 2041 (MO), German Federal Ministry of Education and Research grants 01GQ1002 and 01IS18052 (MO), and the Neuroscience Network North Rhine-Westphalia grant iBehave (MO), B.C.R. was supported by a Ruth L. Kirschstein Predoctoral Fellowship F31NS145737, D.B. was supported by the Boston University Kilachand Fund, N.X.C. was supported by a Garry Goldwater Undergraduate Fellowship.

## Author contributions

G.K. and M.L. conceived the study. G.K. developed the R-type and neuromodulation models, designed and performed all simulations, performed all analyses of the in silico and in vivo data, and prepared the figures. A.B. and M.O. provided the biophysically detailed models, the network embeddings, and the simulation framework. A.B. also advised on the modeling and analyses throughout the project. B.C.R., N.F.-T., D.B., and N.X.C. acquired the in vivo imaging data, and B.C.R. preprocessed it. A.D. supervised the in vivo experiments. M.L. supervised the project. G.K. and M.L. wrote the manuscript with input from all authors.

## Methods

### Biophysically detailed L5PC models

We used all 68 models of a previously published database of biophysically detailed L5PC models (Bast et al., 2025). The models are based on three L5PCs that were recorded in vivo and reconstructed (40, 15 and 13 models per morphology). For each morphology, the models had been selected from large sets of models that reproduce somatic, dendritic and axonal electrophysiology observed in vitro, so as to cover the range of each ion-channel parameter and different biophysical mechanisms of Ca²⁺ AP generation (Bast et al., 2025). All simulations were run in NEURON with variable time-step integration at 34 °C, from an initial membrane potential of −75 mV. The nexus was defined as the main bifurcation of the apical trunk. Somatic and nexus membrane potentials were recorded at the center of the respective sections.

### Implementation of cholinergic and noradrenergic modulation

In every compartment containing HVA calcium channels, 50% of the HVA conductance was replaced by the R-type conductance described in Results. Cholinergic modulation was simulated by multiplying the R-type conductance in the apical dendrite by a scaling factor (ACh factor; 1 = control). Noradrenergic modulation was simulated by shifting the voltage dependence of Ih activation by −20 mV in the soma, axon initial segment, and apical and basal dendrites.

### Validation protocols

#### Somato-dendritic coincidence detection (Larkum et al., 1999a)

A somatic current pulse (1.9 nA, 5 ms, onset 295 ms) evoked a bAP. An EPSP-shaped current (double exponential; rise 1 ms, decay 5 ms; onset 300 ms) was injected at the nexus. Four conditions were simulated: nexus EPSP alone (peak 0.5 nA), somatic pulse alone, both combined, and a strong nexus EPSP alone (2.5 nA).

#### Cholinergic modulation (Williams and Fletcher, 2019)

500-ms current steps (onset 295 ms) were applied at the nexus or at the soma (0.6 nA), under control and with the ACh factor increased. The nexus step amplitude was set to each model’s dendritic threshold: the smallest 200-ms nexus step that evoked a somatic AP. This was determined in 0.1 nA increments starting at 0.5 nA, under control conditions.

#### Ih-dependent tuft excitability (Harnett et al., 2015)

An AMPA conductance (rise 0.5 ms, decay 5 ms), or AMPA plus NMDA conductances (NMDA: rise 0.5 ms, decay 150 ms, voltage-dependent Mg²⁺ block (Lavzin et al., 2012)), was activated at 400 ms at a single location on a distal tuft branch about 1,000 µm from the soma (969–1,045 µm, depending on the morphology). Five input strengths were tested (peak conductance k × Δg, k = 1–5), with control Ih and with Ih activation shifted by −20 mV. The nexus membrane potential was recorded.

### Validation criteria and model selection

Each model was scored on 18 features, each with an explicit acceptance criterion (Table S1). Somatic APs were detected as upward crossings of −20 mV. Voltages “relative to rest” were measured from the median membrane potential over the 20 ms before stimulus onset (50 ms for the tuft-input protocol).

The criteria for each protocol were as follows.

#### Coincidence detection

a. The nexus EPSP alone had to remain subthreshold. (b) The somatic pulse alone had to evoke a single AP and a bAP at the nexus. (c) Pairing the two had to evoke a burst of at least three APs and a dendritic Ca²⁺ plateau. Two-AP bursts were accepted with a penalty. (d) The strong nexus EPSP alone had to evoke a dendritic Ca²⁺ spike and a burst.

#### Cholinergic modulation

a. Under control conditions, current injected at the nexus had to evoke an initial burst followed by somatic silence. (b) With the ACh factor applied, the same input had to evoke sustained firing with a depolarized nexus. (c) The response to somatic current injection had to be unchanged by ACh.

#### Ih-dependent tuft excitability

Compared with control, in the high NE condition (Ih activation shifted by −20 mV) (a) the nexus AMPA response had to be larger at every input strength, (b) the AMPA+NMDA response had to be larger at ≥80% of input strengths, (c) the input needed to evoke a dendritic event (nexus peak ≥ −30 mV) had to be lower.

Each feature’s error was set as follows:

- zero if its criterion was met;
- the feature weight times a fixed tolerance penalty if the value fell outside the criterion but within tolerance;
- otherwise, the feature weight times the distance from the tolerance-adjusted target. A model’s total validation error was the sum of its feature errors.

Because models differ in excitability, two stimulus parameters were set per model: the ACh factor (2, 3, 4, 6, 8, 10, 12 or 16) and the tuft input step (Δg = 2.5, 5, 7.5, 10, 12.5, 15, 20, 25 or 30 nS). For each parameter, we used the weakest value that met all criteria of the corresponding protocol or, if none did, the value with the lowest error. In one model, the nexus EPSP of the coincidence-detection protocol was raised from 0.5 to 0.6 nA. This was the smallest amplitude at which pairing evoked a dendritic Ca²⁺ spike and burst while the EPSP alone remained subthreshold. Models with a total validation error below 15 were retained for all subsequent analyses (37 of 68).

### Naturalistic synaptic drive

#### Synapses

Each R-type-augmented model received 5,300 synapses. The 4,500 excitatory (AMPA + NMDA) synapses were distributed over the apical and basal dendrites in proportion to their membrane length, with a density that increased with distance from the soma. Inhibition was provided by 500 perisomatic GABA_A synapses, placed on the soma and on dendrites within 50 µm of it, and by 300 apical GABA_A + GABA_B synapses biased toward the distal apical dendrite. Excitatory synapses were divided into 15 functional groups (5 apical and 10 basal), and synapses within a group shared a common firing rate. Each inhibitory synapse took its rate from a randomly chosen group in the same domain, so that perisomatic and apical inhibition tracked basal and apical excitation, respectively.

#### Input rates

Every synapse fired as an independent Poisson process whose rate varied in time. The rate combined a network UP/DOWN state, common to all groups, with faster fluctuations around it. The UP/DOWN state alternated with exponentially distributed durations (mean 300 ms UP, 500 ms DOWN) and set each group’s baseline rate. The fluctuations were partly shared across groups and partly group-specific. Shared fluctuations had a timescale of 35 ms, and each group’s private timescale was drawn independently from a uniform distribution between 20 and 50 ms. The shared fraction itself drifted slowly, with a timescale of 1 s, so that periods of more and less correlated input alternated. The rate of group *g* was

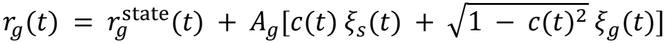

where ξ_s_ and ξ_g_ are unit-variance Ornstein–Uhlenbeck processes (τ_s_ = 35 ms; τ_g_ drawn uniformly from 20–50 ms) and c(t) is the shared fraction:

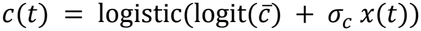

where x is an Ornstein–Uhlenbeck process with τ = 1 s. Rates were clipped to 0–80 Hz.

#### Parameter fitting

For each model, we fit seven parameters: the excitatory and inhibitory conductance scales, the apical NMDA fraction, the maximal UP- and DOWN-state rates, and the mean and variability of the shared fraction. The aim was to bring spontaneous activity into six physiological ranges (Table 1). These ranges covered the somatic membrane potential in the DOWN and UP states, the somatic voltage variability in the UP state, the overall and UP-state firing rates, and the rate of dendritic Ca²⁺ plateaus. Fitness was the weighted sum of squared deviations from the center of each range, normalized by its half-width and averaged over five input seeds. Parameters were searched in two stages. First, 200 quasi-random (Sobol) parameter combinations were evaluated for each of 20 models and rescored with the final target ranges. Second, CMA-ES (population 12; candidates screened on 2 seeds, with the best 3 per generation confirmed on 5 seeds; up to 15 generations) was run for the remaining 17 models and for 2 of the Sobol-searched models. It was initialized from the best Sobol solutions of the same model or, for models without a Sobol search, of models with the same morphology. Each model used its lowest-fitness parameter set (fitness 0.29–2.40), which came from the Sobol stage for 18 models and from CMA-ES for 19.

**Table 1:** Target ranges for fitting the in vivo-like synaptic drive. Fitness was the weighted sum of squared deviations of each measure from the center of its range, normalized by the range’s half-width and averaged over five input seeds.

| **Metric** | **Range** | **Weight** |
|---|---|---|
| DOWN-state somatic Vm | −77 to −67 mV | 1.0 |
| UP-state somatic Vm | −68 to −60 mV | 1.0 |
| UP-state somatic Vm SD | 2–6 mV | 1.0 |
| Overall firing rate | 0.5–5 Hz | 1.5 |
| UP-state firing rate | 2–10 Hz | 1.5 |
| Dendritic Ca<sup>2+</sup>-plateau rate | 0.2–0.7 Hz | 2.0 |

### In vivo GRAB imaging and deconvolution

GRAB-ACh3.0 or GRAB-NE3.1 was imaged simultaneously with jRGECO1a in Thy1-jRGECO1a GP8.20 mouse line (Dana et al., 2016) using the mesoscopic widefield imaging system described in Doran et al. (2024). All animal procedures and imaging were performed as described in Rauscher et al. (2026). In brief, we imaged spontaneous activity in awake mice that were head-fixed under the microscope objective. The mice were placed in a hammock and displayed epochs of whisking/movement interleaved with quiet rest. A single sCMOS camera was sequentially recording a green fluorescence channel (GRAB sensor, 470 nm excitation), a red fluorescence channel (jRGECO1a, 565 nm excitation) through a dual-band dichroic mirror, and two reflectance channels (525 nm and 625 nm) used for hemodynamic artifact correction, at 10 Hz over a 10×10 mm field of view covering the dorsal cortex. From this dataset we used the lower-limb somatosensory cortex region of interest. Each trial’s ACh or NE trace was deconvolved to remove the sensor’s own binding kinetics: the raw trace was Gaussian-smoothed (10-sample window) to obtain a per-trial noise estimate (variance ratio of the raw-minus-smoothed residual to the smoothed signal), then deconvolved by Wiener filtering against a mono-exponential kernel matched to the sensor’s reported decay time constant (τ = 0.58 s, GRAB-ACh3.0; τ ≈ 1.5 s, estimated in vivo, GRAB-NE3.1), using this trial-specific noise-to-signal ratio, after symmetric edge-padding (5 s) to suppress boundary ringing.

### GRAB-driven simulations and estimated jRGECO1a signal

Deconvolved ACh and NE traces were linearly rescaled onto a fixed range of the corresponding model parameter and played into the synaptic-drive model. For ACh, this was the apical R-type conductance scale (0.1–3.5). For NE, it was the Ih activation shift (+20 to −25 mV). Each neuromodulator was represented by three 120-s epochs. We simulated eight models, four per morphology (models 0, 12, 16 and 38 of morphology 1; 46, 47, 50 and 52 of morphology 2), with 40 repetitions per model. Each repetition used an independent realization of the synaptic input, generated independently of the neuromodulator trace (320 traces per epoch).

To compare the simulations with widefield jRGECO1a imaging, we derived an estimated fluorescence signal from dendritic Ca²⁺ spikes at the nexus. These were defined as in the rest of the study: nexus potential above −50 mV for more than 10 ms, with a peak above −20 mV. Ca²⁺-spike episodes were represented as a binary time series at 1-ms resolution. This series was convolved with the kernel k(t) = (1 − e^(−t/τ*rise))·e^(−t/τ*decay) (τ*rise = 65 ms, τ*decay = 250 ms, normalized to a peak of 1), which approximates jRGECO1a kinetics (Dana et al., 2016), and sampled at the 10-Hz imaging rate. The first second of each simulation was discarded. This estimate ignores Ca²⁺ entering through NMDA receptors and graded changes in Ca²⁺ concentration. To test whether this matters, we reran one model (model 16) while also recording the nexus Ca²⁺ concentration and NMDA currents, and built a second estimate that includes both (Fig. S3). The two estimates were closely correlated (r = 0.92–0.96) and gave similar coupling with NE. Coupling with ACh was weaker with the Ca²⁺-spike estimate (r = 0.71–0.76 versus 0.84–0.87), so our estimate, if anything, underestimates the cholinergic coupling.

Each model’s traces were expressed as ΔF/F relative to that model’s mean signal in the epoch, so that all models contributed equally to the average. Coupling was the peak of the normalized cross-correlation between the z-scored neuromodulator and Ca²⁺ traces within ±5 s, taking the value of largest absolute magnitude. For NE, the sign of the Ih shift was reversed, so that positive correlations indicate more Ca²⁺ activity at higher NE, as in vivo. A null distribution was built separately for each neuromodulator by cross-correlating the in vivo Ca²⁺ signal with a neuromodulator trace from a different session of the same behavioral type (“active”; 15 ACh and 19 NE sessions; 2,000 draws each). To estimate how coupling depends on pooling, we averaged random subsets of N repetitions per model (200 subsets per N) before computing the coupling.

### Anatomically constrained whisker-stimulation network

Thalamocortical (VPM) and intracortical (L2–L6) synaptic input was provided by an anatomically realistic network model of rat vS1 (Egger et al., 2014, 2020). This model reproduces the 3D geometry, the cell-type-specific neuron numbers and the connectivity of barrel cortex and VPM. We followed the network-activation protocol of Bast et al. (2024, 2025) and used their published network embeddings, presynaptic activity profiles, synaptic strengths and simulation code. Each model was embedded at the center of the C2 column, and the C2 whisker was stimulated. Each presynaptic neuron fired as a Poisson process, first at a cell-type-specific ongoing rate and then, from 445 ms into the simulation, according to a cell-type-specific post-stimulus time histogram (PSTH) recorded in vivo. Excitatory input, including VPM, was resolved into 179 populations defined by cell type and cortical column. Inhibitory input came from a single population with its own whisker-evoked PSTH and contributed 5,000 synapses distributed uniformly over the dendrites. In total, each model received approximately 26,000 synapses, consistent with the ∼24,000 reported for L5PTs (Egger et al., 2020). Synaptic strengths were taken from each model’s entry in the published database.

As in Bast et al. (2025), inhibition was set by three parameters: a scale factor for its ongoing rate, a scale factor for its evoked PSTH, and a shift of the PSTH by 0, −1 or −2 ms. Bast et al. (2025) list, for each model, the parameter combinations that reproduce in vivo ongoing and evoked activity. Because our models contained an R-type conductance, we resimulated every listed combination (control condition, published stimulus strength, 30 trials). We retained the combinations that still met their criteria: an ongoing rate above 0 and at most 11 Hz, at least one evoked spike, and bursts of two and three spikes in at most 40% and 13% of trials, respectively. In addition, ongoing activity could not be dominated by dendritic Ca²⁺ events (a pre-stimulus event in at most 25% of trials). For each model, we used the two retained combinations whose probability of an evoked Ca²⁺ spike at the published stimulus strength was closest to 0.5. This gave 73 network configurations, because one model had only a single retained combination.

We varied stimulus strength by scaling the stimulus-evoked component of every presynaptic population’s firing rate (its increase above baseline in each time bin) by a factor of 0 to 1.4, in steps of 0.2. A factor of 1 reproduces the in vivo evoked response, and ongoing activity was unaffected. Each stimulus strength was combined with nine neuromodulatory conditions. ACh scaled the apical R-type conductance by 0.33, 1 or 3. NE shifted Ih activation by −20, 0 or +20 mV in the soma, axon initial segment and apical and basal dendrites. Each combination was simulated in 30 trials per network configuration, with the same 30 input seeds in every condition (157,680 trials in total).

A trial was scored as containing a sensory-evoked Ca²⁺ spike if a Ca²⁺ spike (defined above) began 0–30 ms after the first evoked input and peaked within 25 ms of its onset. The somatic response was the number of somatic spikes (upward crossings of −20 mV) 0–41 ms after the first evoked input, the onset window of Bast et al. (2025). From this we subtracted the number expected from the spontaneous rate of the same configuration and condition (245–445 ms of simulated time, pooled over trials). Trials were excluded if the nexus was in the midst of a Ca²⁺ event at the first evoked input, or had completed one less than 50 ms earlier. Trials with somatic depolarization block (soma above −50 mV for more than 25 ms) were also excluded. Together, these exclusions removed 6.3% of trials.

For each network configuration, we fitted the probability of a Ca²⁺ spike by logistic regression on single trials, with stimulus strength and condition as predictors and one slope shared by all conditions. The threshold shift of a condition relative to control was −β*condition/β*stimulus, in units of stimulus strength; negative values indicate a more sensitive dendrite. Configurations with fewer than 10 Ca²⁺ spikes across all conditions were not fitted (2 of 73).

Threshold shifts were summarized per model as the median over its configurations. They were tested across models with a Wilcoxon signed-rank test, Holm-corrected over the eight non-control conditions, and are reported as medians with bootstrap 95% confidence intervals (2,000 resamples of models). Interactions were tested in the same way on shift(ACh, NE) − shift(ACh) − shift(NE). Somatic effects were tested on the change from control in evoked spikes, averaged over stimulus strengths.

For the burst analysis, somatic responses were classified as one, two, or three or more spikes. We computed the probability of a Ca²⁺ spike given each response type, and the probability of a burst given the presence or absence of a Ca²⁺ spike, per model and then averaged across models. Neurometric curves show the mean ± SEM across models, with configurations averaged within each model first, and are overlaid with four-parameter logistic fits for display.

### BAC threshold, duration and coincidence-window grid

For each of the 37 validated models, we varied ACh and NE over a fully crossed 30 × 30 grid. ACh scaled the apical R-type conductance from 0.1 to 5 (log-spaced). NE shifted Ih activation from −20 to +20 mV (linearly spaced) in the soma, axon initial segment and apical and basal dendrites. Simulations used NEURON with variable time-step integration at 34 °C.

At each grid point, we applied the BAC protocol: a 5-ms somatic current pulse paired with an EPSP-shaped current injected at the nexus (double exponential; rise 1 ms, decay 5 ms). Because neuromodulation changes excitability, both stimuli were recalibrated at every grid point. The somatic pulse was set 0.1 nA above the threshold for a single action potential, found by binary search (0–4 nA, 12 iterations). The BAC threshold (Fig. 4B) was the smallest nexus EPSP that, starting 5 ms after the somatic pulse, evoked a dendritic Ca²⁺ spike. It was also found by binary search (0–6 nA, 12 iterations).

With the nexus EPSP set 0.1 nA above the BAC threshold, we measured two further properties. Ca²⁺-spike duration (Fig. 4C) was the time between the first and last crossings of −50 mV. The coincidence-detection window (Fig. 4D) was the range of delays between EPSP onset and somatic-pulse onset, from −30 to +30 ms, over which pairing evoked a Ca²⁺ spike. A scan in 5-ms steps located the window, and each edge was then refined by binary search to about 0.04 ms. At 993 of the 33,300 grid points (in 7 models), the somatic pulse alone evoked a Ca²⁺ spike. At these points the BAC threshold was effectively zero (below 0.01 nA) and the window spanned the whole tested range.

To quantify how much of each measure was controlled by ACh, by NE and by their interaction, we partitioned the variance of each 30 × 30 surface as in a two-way ANOVA without replication. The ACh component is the variance of the row means, in which each ACh level is averaged over all NE levels. The NE component is the variance of the column means. The interaction component is the remaining variance, the part not explained by the sum of the two. Because the grid is balanced, the three components sum to the total variance, and each is reported as a fraction of it (η²). The decomposition was computed for each model and for the model-mean surface. To test its robustness to the extent of the grid, we repeated it on the model-mean surface over two smaller ranges: ACh 0.33–3× with Ih shifts of ±10 mV, and ACh 0.5–2× with Ih shifts of ±5 mV.

The interaction surfaces in Fig. 4B–D (bottom row) show, at each grid point, how far the combined effect departs from the sum of the individual effects, each measured relative to control:

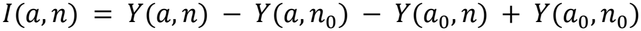

Here a₀ and n₀ are the grid values closest to ACh ×1 and an Ih shift of 0 mV. Like the interaction component of the variance decomposition, I is zero wherever the two modulators act additively. It is referenced to control rather than to the grid average, however, so the two measures are not numerically identical. Finally, we assessed the direction of each effect per model by the Spearman correlation of each measure with ACh level and with NE level, taking NE level as the Ih shift with its sign reversed.

### 3 × 3 factorial single-neuron dynamics grid

Each of the 37 validated models was driven by its fitted synaptic input with 35 independent input seeds, giving 1,295 model–seed pairs. For each pair, we simulated a 3 × 3 grid of ACh (apical R-type conductance ×0.33, ×1 or ×3) and NE (Ih activation shift of +15, 0 or −15 mV), with the synaptic input identical across all nine conditions. Each model–seed pair could therefore be treated as a subject in a repeated-measures design. From each trial we extracted four measures: somatic firing rate, the coefficient of variation (CV) of the interspike intervals, the rate of dendritic Ca²⁺ spikes (defined above) and their mean duration. Trials with depolarization block were excluded (34 of 11,655 trials). Depolarization block was defined as a single nexus plateau longer than 300 ms, or a silent soma held above −55 mV for more than 500 ms.

Because the nine conditions were compared within model–seed pairs, error bars show within-subject SEMs (Cousineau, 2005; Morey, 2008). These remove variability between pairs that is shared across conditions: each pair’s mean across conditions is subtracted before the SEM is computed, with Morey’s correction for the number of conditions. Firing rate, CV and Ca²⁺-spike rate used the pairs with values in all nine conditions (n = 1,221–1,278, depending on the measure). Ca²⁺-spike duration is undefined in trials without a Ca²⁺ spike, so it was averaged over the available trials in each condition (n = 388–1,191).

To test whether ACh and NE combined additively, we computed an interaction contrast for each model–seed pair at each of the four conditions in which both modulators departed from control:

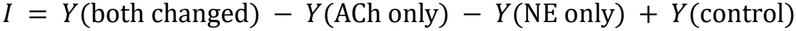

I is zero when the two effects add. It was tested against zero with a one-sample t-test and a Wilcoxon signed-rank test, Holm-corrected across the 16 tests (four conditions × four measures). Variance in each measure was partitioned into ACh, NE and interaction components with the same two-way decomposition as for the BAC grid. The decomposition was applied to each pair’s 3 × 3 table, and sums of squares were pooled over the pairs of each model (per-model fractions) or over all pairs (overall fraction).

For the low-dimensional view of the nine conditions (Fig. 5F), each measure was expressed as its change from control and divided by its SD across the nine conditions. PCA was then applied to the resulting 9 × 4 matrix of condition means. Confidence intervals (95%) were obtained by bootstrap over model–seed pairs (2,000 resamples), with each resample projected onto the same principal axes.

## Supplementary Information

**Figure S1:**
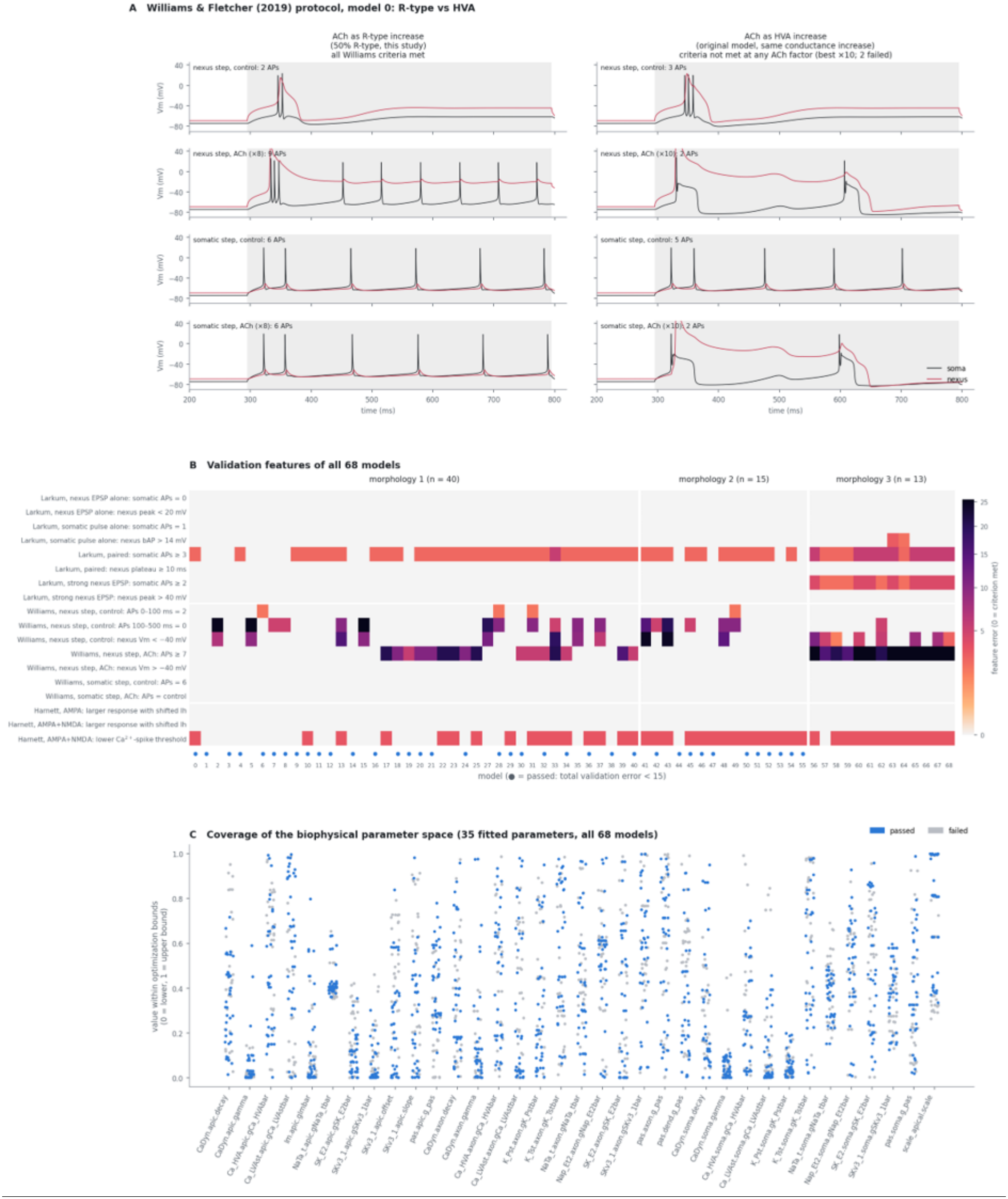
Validation of the model ensemble. **(A)** Williams and Fletcher (2019) protocol in model 0, with cholinergic modulation simulated as an increase of the apical R-type conductance (left; 50% of the HVA conductance replaced by R-type, as in all simulations of this study) or as the same increase of the total apical calcium conductance through the generic HVA channel of the original model (right). Rows: 500-ms current step (shaded) at the nexus (at the dendritic threshold of the model) and at the soma (0.6 nA), each under control and ACh conditions; somatic (black) and nexus (red) membrane potential. For each implementation, the ACh factor was selected as in the validation (Methods). With R-type, ACh converted the accommodating response to the nexus step into sustained firing without changing the response to the somatic step; with HVA, no ACh factor did so (shown: the factor with the lowest error). **(B)** Error of each validation feature (rows; Table S1) for all 68 models (columns), grouped by morphology. Gray: criterion met; color: feature error. Dots mark the 37 models that passed the validation (total validation error < 15). **(C)** Values of the 35 fitted biophysical parameters of all 68 models, normalized to the parameter bounds of the original model optimization (Bast et al., 2025). Blue: passed; gray: failed.

**Figure S2:**
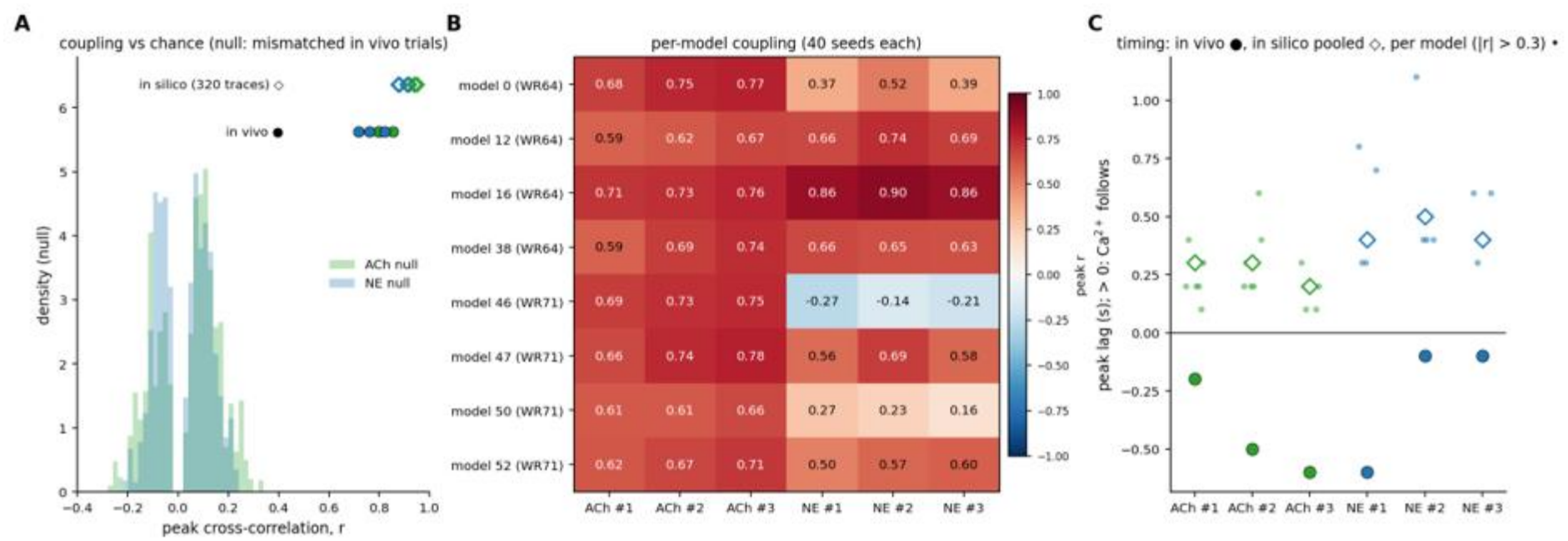
In vivo and in silico coupling between neuromodulator level and calcium. **(A)** Null distributions of the peak cross-correlation between jRGECO1a and a mismatched GRAB trace from a different active session (2,000 draws per neuromodulator), with the peak cross-correlation of the three ACh and three NE example epochs in vivo (filled circles; single trials) and in silico (open diamonds; mean of 8 models × 40 stochastic-input repetitions, each model normalized to its own baseline). In silico NE correlations are computed against NE level (the inverse of the Ih activation shift). **(B)** Peak cross-correlation of each model (mean of its 40 stochastic-input repetitions) for each epoch. **(C)** Lag of the peak cross-correlation for each epoch in vivo (filled circles), for the pooled in silico trace (open diamonds) and for individual models with |r| > 0.3 (dots). Positive lags: calcium follows the neuromodulator.

**Figure S3:**
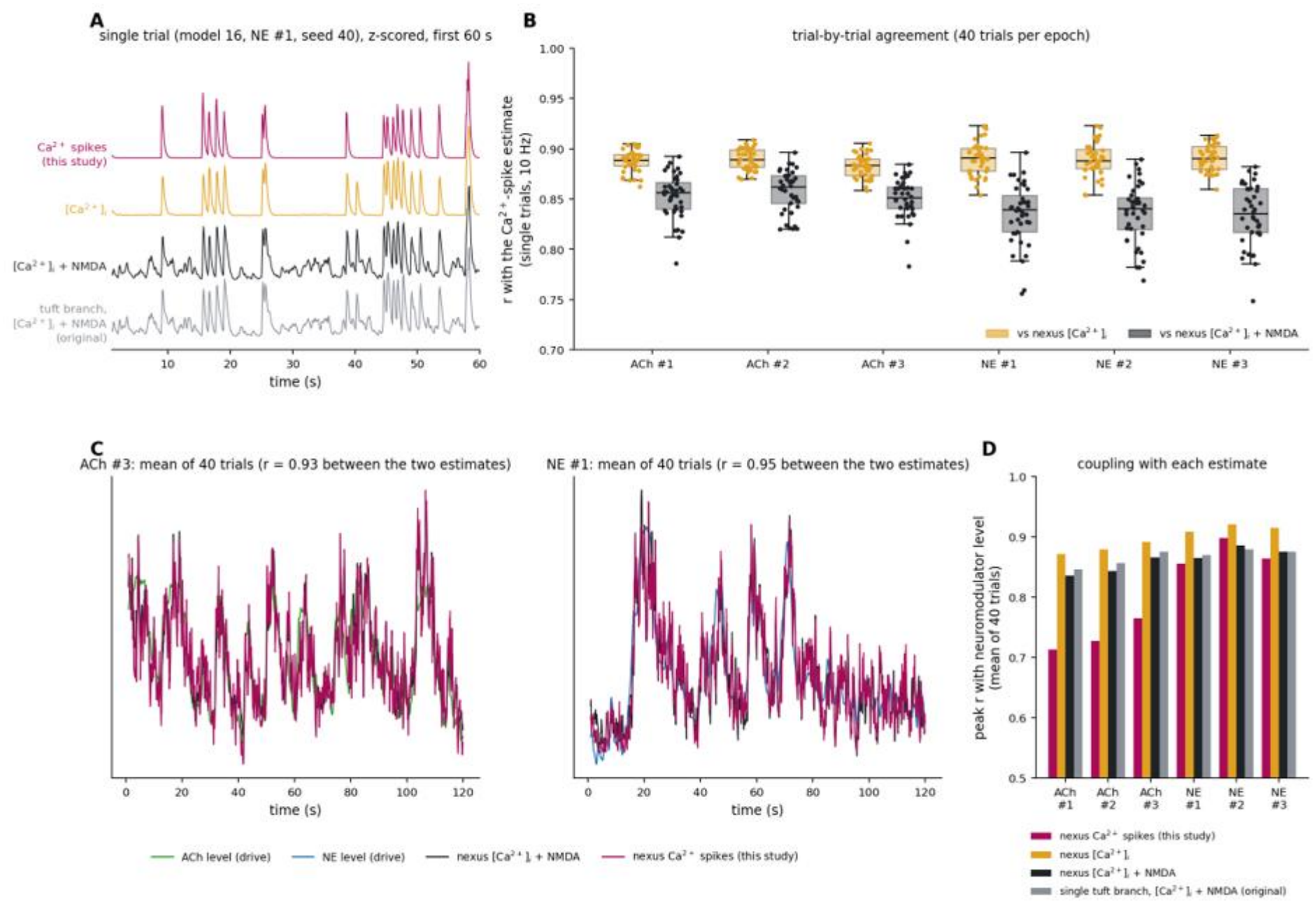
The nexus Ca²⁺-spike estimate of jRGECO1a compared with estimates that include the Ca²⁺ concentration and NMDA calcium. Model 16, with the 40 stochastic-input repetitions and six epochs of the GRAB-driven simulations, rerun with additional recordings of the nexus [Ca²⁺]i and of the NMDA current of the synapses on the nexus and its two daughter sections. All estimates use the same jRGECO1a kernel and are sampled at 10 Hz. **(A)** One trial (NE epoch 1, first 60 s, z-scored): the estimate used in this study (nexus Ca²⁺-spike episodes), the nexus [Ca²⁺]i change, the nexus [Ca²⁺]i change plus an NMDA calcium proxy (the construction of the original estimate, applied at the nexus), and the original single-tuft-branch estimate. **(B)** Correlation of the Ca²⁺-spike estimate with the nexus [Ca²⁺]i estimate (orange) and with the nexus [Ca²⁺]i + NMDA estimate (black) in single trials (40 per epoch). **(C)** Mean of the 40 trials of one ACh and one NE epoch: driving trace, [Ca²⁺]i + NMDA estimate and Ca²⁺-spike estimate; r is the correlation between the two estimates. **(D)** Peak cross-correlation between the neuromodulator level and the 40-trial mean of each estimate.

**Figure S4:**
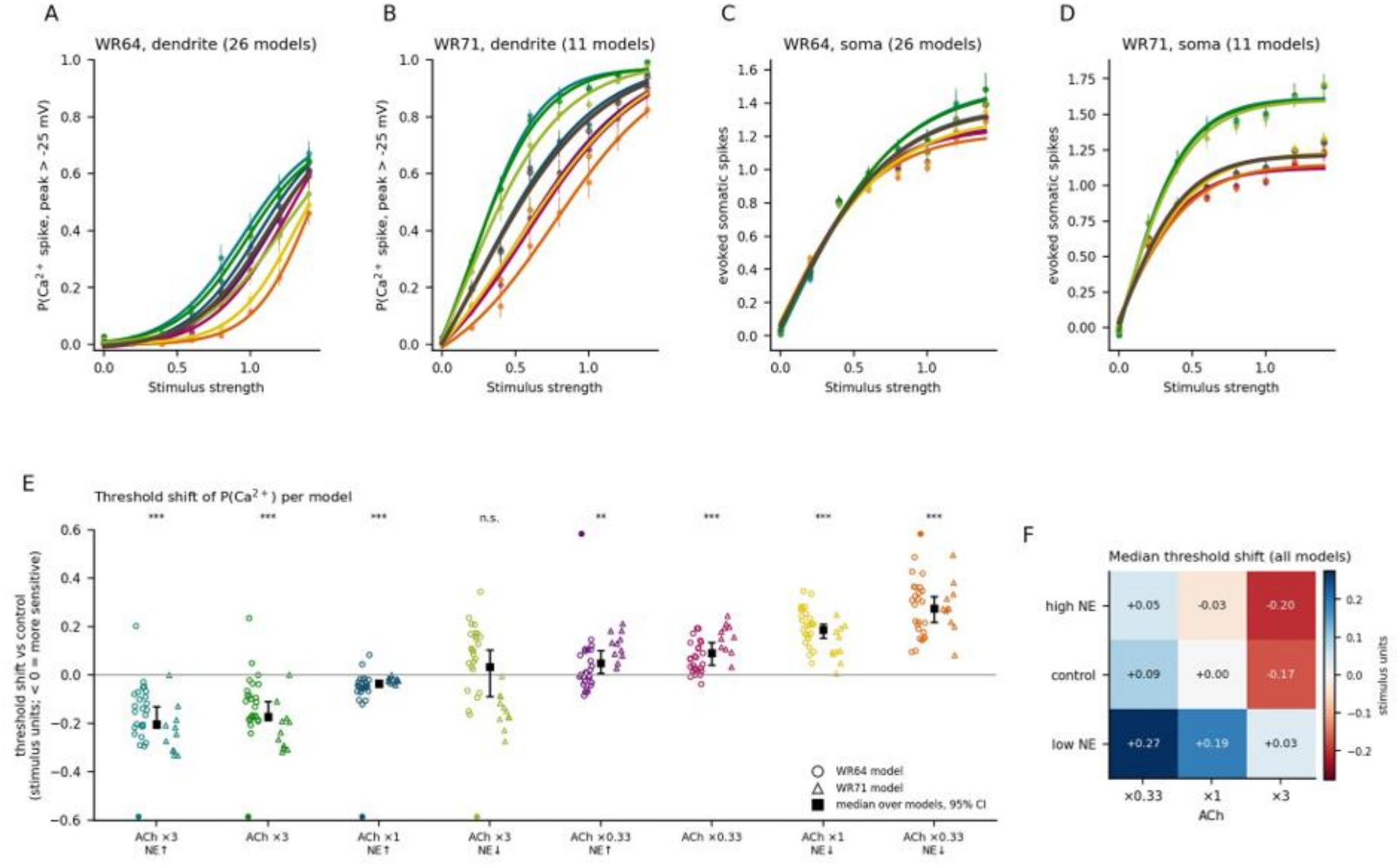
Whisker-evoked responses per morphology and threshold shifts across the model population. **(A, B)** Neurometric curves for dendritic Ca²⁺ (probability of a sensory-evoked Ca²⁺ spike, as in Fig. 3E) for the models of morphology 1 (A; 26 models) and morphology 2 (B; 11 models), mean ± SEM over models, with four-parameter logistic fits; colors as in Fig. 3. **(C, D)** As in (A, B), for somatic output (evoked somatic spikes, as in Fig. 3G). **(E)** Threshold shift of the dendritic neurometric curve relative to control for the eight non-control conditions (negative values, more sensitive; Methods): one point per model (median over its network configurations; circles, morphology 1; triangles, morphology 2; filled symbols, values beyond the axis range). Black squares, median over the 37 models with bootstrap 95% confidence interval; asterisks, Wilcoxon signed-rank test across models, Holm-corrected over the eight conditions (* p < 0.05, ** p < 0.01, *** p < 0.001; n.s., not significant). **(F)** Median threshold shift across models for the 3 × 3 grid of ACh and NE (control = 0).

**Table S1:** Validation features and acceptance criteria. Features of the three validation protocols (Methods). "rel. rest": relative to the median membrane potential before stimulus onset. Values in parentheses are tolerances. For the Williams protocol, AP windows are relative to step onset; the ACh condition uses each model’s selected ACh factor.

| **Protocol / condition** | **Feature** | **Criterion** | **Weight** |
|---|---|---|---|
| Larkum: nexus EPSP alone | somatic APs | = 0 | 1 |
|  | nexus peak (rel. rest) | < 20 mV | 1 |
| Larkum: somatic pulse alone | somatic APs | = 1 (± 1) | 1 |
|  | nexus bAP amplitude (rel. rest) | > 14 mV | 2 |
| Larkum: paired | somatic APs | ≥ 3 (2 accepted, penalty 0.5) | 5 |
|  | nexus time > 20 mV above rest | ≥ 10 ms | 4 |
| Larkum: strong nexus EPSP | somatic APs | ≥ 2 | 2 |
|  | nexus peak (rel. rest) | > 40 mV | 2 |
| Williams: nexus step, control | APs 0–100 ms | = 2 (± 1) | 1 |
|  | APs 100–500 ms | = 0 | 5 |
|  | mean nexus Vm 200–500 ms | < −40 mV | 1 |
| Williams: nexus step, ACh | APs 0–500 ms | ≥ 7 | 5 |
|  | mean nexus Vm 100–500 ms | > −40 mV | 2 |
| Williams: somatic step, control | APs | = 6 (± 3) | 5 |
| Williams: somatic step, ACh | APs | = control (± 1) | 3 |
| Harnett: AMPA | fraction of inputs with larger response under shifted Ih | = 1 | 3 |
| Harnett: AMPA+NMDA | calcium-spike threshold shift | ≥ 1 input step | 3 |
|  | fraction of inputs with larger response under shifted Ih | ≥ 0.8 | 3 |

## References

Almog M, Korngreen A (2009) Characterization of voltage-gated Ca^2+^ conductances in layer 5 neocortical pyramidal neurons from rats. PLoS One 4:e4841.

Aston-Jones G, Cohen JD (2005) An integrative theory of locus coeruleus-norepinephrine function: adaptive gain and optimal performance. Annu Rev Neurosci 28:403–450.

Bast A, Oberlaender M (2021) Ion channel distributions in cortical neurons are optimized for energy-efficient active dendritic computations. bioRxiv 2021.12.11.472235. 10.1101/2021.12.11.472235

Bast A, Fruengel R, de Kock CPJ, Oberlaender M (2024) Network-neuron interactions underlying sensory responses of layer 5 pyramidal tract neurons in barrel cortex. PLoS Comput Biol 20:e1011468.

Bast A, Guest JM, Fruengel R, Narayanan RT, de Kock CPJ, Oberlaender M (2025) Thalamus enables active dendritic coupling of inputs arriving at different cortical layers. Nat Commun 16:8327.

Breton-Provencher V, Drummond GT, Feng J, Li Y, Sur M (2022) Spatiotemporal dynamics of noradrenaline during learned behaviour. Nature 606:732–738.

Chen N, Sugihara H, Sur M (2015) An acetylcholine-activated microcircuit drives temporal dynamics of cortical activity. Nat Neurosci 18:892–902.

Collins L, Francis J, Emanuel B, McCormick DA (2023) Cholinergic and noradrenergic axonal activity contains a behavioral-state signal that is coordinated across the dorsal cortex. eLife 12:e81826.

Cousineau D (2005) Confidence intervals in within-subject designs: a simpler solution to Loftus and Masson’s method. Tutor Quant Methods Psychol 1:42–45.

Dana H, Mohar B, Sun Y, Narayan S, Gordus A, Hasseman JP, Tsegaye G, Holt GT, Hu A, Walpita D, Patel R, Macklin JJ, Bargmann CI, Ahrens MB, Schreiter ER, Jayaraman V, Looger LL, Svoboda K, Kim DS (2016) Sensitive red protein calcium indicators for imaging neural activity. eLife 5:e12727.

Doran PR, Fomin-Thunemann N, Tang RP, Balog D, Zimmerman B, Kılıç K, Martin EA, Kura S, Fisher HP, Chabbott G, Herbert J, Rauscher BC, Jiang JX, Sakadžić S, Boas DA, Devor A, Chen IA, Thunemann M (2024) Widefield in vivo imaging system with two fluorescence and two reflectance channels, a single sCMOS detector, and shielded illumination. Neurophotonics 11:034310.

Druckmann S, Banitt Y, Gidon A, Schürmann F, Markram H, Segev I (2007) A novel multiple objective optimization framework for constraining conductance-based neuron models by experimental data. Front Neurosci 1:7–18.

Egger R, Dercksen VJ, Udvary D, Hege HC, Oberlaender M (2014) Generation of dense statistical connectomes from sparse morphological data. Front Neuroanat 8:129.

Egger R, Narayanan RT, Guest JM, Bast A, Udvary D, Messore LF, Das S, de Kock CPJ, Oberlaender M (2020) Cortical output is gated by horizontally projecting neurons in the deep layers. Neuron 105:122–137.e8.

Feng J, Dong H, Lischinsky JE, Zhou J, Deng F, Zhuang C, Miao X, Wang H, Li G, Cai R, Xie H, Cui G, Lin D, Li Y (2024) Monitoring norepinephrine release in vivo using next-generation GRAB_NE_ sensors. Neuron 112:1930–1942.e6.

Fişek M, Herrmann D, Egea-Weiss A, Cloves M, Bauer L, Lee TY, Russell LE, Häusser M (2023) Cortico-cortical feedback engages active dendrites in visual cortex. Nature 617:769–776.

Gupta J, Chiu C, Veneto F, Gjorgjieva J, Higley MJ (2026) Cholinergic and adrenergic modulation sculpts parallel inhibition of SST-INs in visual cortex. bioRxiv 2026.10.28.762553. 10.64898/2026.10.28.762553

Hangya B, Ranade SP, Lorenc M, Kepecs A (2015) Central cholinergic neurons are rapidly recruited by reinforcement feedback. Cell 162:1155–1168.

Harnett MT, Magee JC, Williams SR (2015) Distribution and function of HCN channels in the apical dendritic tuft of neocortical pyramidal neurons. J Neurosci 35:1024–1037.

Harris KD, Shepherd GMG (2015) The neocortical circuit: themes and variations. Nat Neurosci 18:170–181.

Hay E, Hill S, Schürmann F, Markram H, Segev I (2011) Models of neocortical layer 5b pyramidal cells capturing a wide range of dendritic and perisomatic active properties. PLoS Comput Biol 7:e1002107.

Jing M et al. (2020) An optimized acetylcholine sensor for monitoring in vivo cholinergic activity. Nat Methods 17:1139–1146.

Kuchibhotla KV, Gill JV, Lindsay GW, Papadoyannis ES, Field RE, Sten TAH, Miller KD, Froemke RC (2017) Parallel processing by cortical inhibition enables context-dependent behavior. Nat Neurosci 20:62–71.

Labarrera C, Deitcher Y, Dudai A, Weiner B, Kaduri Amichai A, Zylbermann N, London M (2018) Adrenergic modulation regulates the dendritic excitability of layer 5 pyramidal neurons in vivo. Cell Rep 23:1034–1044.

Larkum M (2013) A cellular mechanism for cortical associations: an organizing principle for the cerebral cortex. Trends Neurosci 36:141–151.

Larkum ME, Zhu JJ, Sakmann B (1999a) A new cellular mechanism for coupling inputs arriving at different cortical layers. Nature 398:338–341.

Larkum ME, Kaiser KM, Sakmann B (1999b) Calcium electrogenesis in distal apical dendrites of layer 5 pyramidal cells at a critical frequency of back-propagating action potentials. Proc Natl Acad Sci U S A 96:14600–14604.

Larkum ME, Senn W, Lüscher HR (2004) Top-down dendritic input increases the gain of layer 5 pyramidal neurons. Cereb Cortex 14:1059–1070.

Lavzin M, Rapoport S, Polsky A, Garion L, Schiller J (2012) Nonlinear dendritic processing determines angular tuning of barrel cortex neurons in vivo. Nature 490:397–401.

Li X, Bucher D, Nadim F (2018) Distinct co-modulation rules of synapses and voltage-gated currents coordinate interactions of multiple neuromodulators. J Neurosci 38:8549–8562.

Major G, Larkum ME, Schiller J (2013) Active properties of neocortical pyramidal neuron dendrites. Annu Rev Neurosci 36:1–24.

Marder E, Taylor AL (2011) Multiple models to capture the variability in biological neurons and networks. Nat Neurosci 14:133–138.

Maristany de las Casas E, Killmann K, Drüke M, Münster L, Ebner C, Sachdev R, Jaeger D, Larkum ME (2026) Tuft dendrites in frontal motor cortex enable flexible learning. Science 392:eadx4358.

Morey RD (2008) Confidence intervals from normalized data: a correction to Cousineau (2005). Tutor Quant Methods Psychol 4:61–64.

Prinz AA, Bucher D, Marder E (2004) Similar network activity from disparate circuit parameters. Nat Neurosci 7:1345–1352.

Rauscher BC et al. (2026) The neurovascular impulse response function differentially reflects intrinsic neuromodulation across cortical regions. Nat Neurosci 29:1203–1211.

Reimer J, McGinley MJ, Liu Y, Rodenkirch C, Wang Q, McCormick DA, Tolias AS (2016) Pupil fluctuations track rapid changes in adrenergic and cholinergic activity in cortex. Nat Commun 7:13289.

Reuveni I, Friedman A, Amitai Y, Gutnick MJ (1993) Stepwise repolarization from Ca^2+^ plateaus in neocortical pyramidal cells: evidence for nonhomogeneous distribution of HVA Ca^2+^ channels in dendrites. J Neurosci 13:4609–4621.

Sara SJ (2009) The locus coeruleus and noradrenergic modulation of cognition. Nat Rev Neurosci 10:211–223.

Schiller J, Schiller Y, Stuart G, Sakmann B (1997) Calcium action potentials restricted to distal apical dendrites of rat neocortical pyramidal neurons. J Physiol 505:605–616.

Shai AS, Anastassiou CA, Larkum ME, Koch C (2015) Physiology of layer 5 pyramidal neurons in mouse primary visual cortex: coincidence detection through bursting. PLoS Comput Biol 11:e1004090.

Stuart GJ, Spruston N (2015) Dendritic integration: 60 years of progress. Nat Neurosci 18:1713–1721.

Su Z et al. (2026) Topographic structure and function of locus coeruleus noradrenaline neurons. Nature 659:459–468.

Suzuki M, Larkum ME (2020) General anesthesia decouples cortical pyramidal neurons. Cell 180:666–676.e13.

Takahashi N, Oertner TG, Hegemann P, Larkum ME (2016) Active cortical dendrites modulate perception. Science 354:1587–1590.

Takahashi N, Ebner C, Sigl-Glöckner J, Moberg S, Nierwetberg S, Larkum ME (2020) Active dendritic currents gate descending cortical outputs in perception. Nat Neurosci 23:1277–1285.

Tian P, Devor A, Sakadžić S, Dale AM, Boas DA (2011) Monte Carlo simulation of the spatial resolution and depth sensitivity of two-dimensional optical imaging of the brain. J Biomed Opt 16:016006.

Wang H, Ortega HK, Kelly EB, Indajang J, Savalia NK, Glaeser-Khan S, Feng J, Li Y, Kaye AP, Kwan AC (2025) Frontal noradrenergic and cholinergic transients exhibit distinct spatiotemporal dynamics during competitive decision-making. Sci Adv 11:eadr9916.

Williams SR, Fletcher LN (2019) A dendritic substrate for the cholinergic control of neocortical output neurons. Neuron 101:486–499.e4.

Yaeger CE, Ringach DL, Trachtenberg JT (2019) Neuromodulatory control of localized dendritic spiking in critical period cortex. Nature 567:100–104.

